# Naïve-to-primed human pluripotent conversion captures the dynamics of large tandem array repression in development and disease

**DOI:** 10.64898/2026.12.03.769964

**Authors:** Takumi Kishimoto, Mitsuru Sasaki-Honda, Mio Iwasaki, Taro Tsujimura, Takuya Yamamoto, Yasuhiro Takashima, Hidetoshi Sakurai

## Abstract

DNA methylation is extensively remodelled during early human development, with genome-wide demethylation after fertilization followed by de novo methylation post-implantation. Facioscapulohumeral muscular dystrophy (FSHD) shows an abnormal epigenetic state in the D4Z4 repeat array, but when and how it arises during development remain unclear. We describe a human pluripotent stem cell model of naïve-to-reprimed transition that reconstructs repressive epigenome establishment at D4Z4. D4Z4 repression is re-established in non-FSHD- but impaired in FSHD-derived iPSCs, revealing how disease-associated epigenetic abnormalities emerge before skeletal muscle differentiation and pathological *DUX4* activation. Haplotype-resolved long-read analysis reveals distinct DNA methylation dynamics among D4Z4 arrays of different repeat lengths within the same genetic background, implicating repeat architecture in the efficiency of repression establishment. D4Z4 locus-specific proteomics and spatial analyses identify nuclear organization as an additional regulatory layer. Depleting the nucleolar protein NPM1 reduces D4Z4 nucleolar association and delays DNA methylation. In contrast, loss of SMCHD1 strongly impairs DNA methylation across D4Z4 arrays but has limited effect on other repetitive regions, revealing a critical role for SMCHD1. Our findings identify an early developmental origin of FSHD-associated epigenetic dysregulation and suggest that D4Z4 repeat architecture, SMCHD1 function, and nuclear organization constitute distinct but interacting layers shaping D4Z4 repression.

**GRAPHICAL ABSTRACT:** 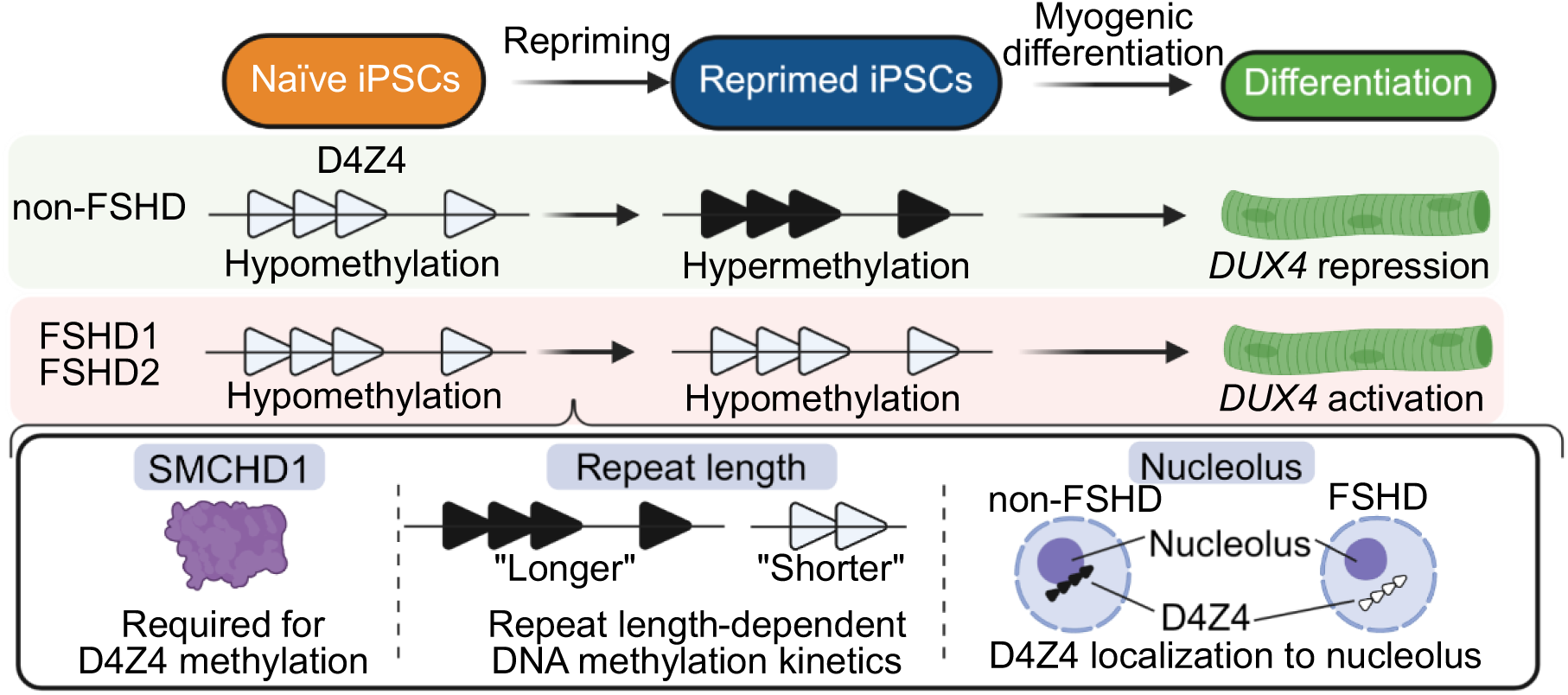

## INTRODUCTION

During early human embryogenesis, the genome undergoes extensive epigenetic reprogramming. After global DNA demethylation in the pre-implantation embryo, de novo DNA methylation is progressively re-established during subsequent stages, setting a developmental window in which stable somatic epigenetic states are formed[1]. Many of the widespread repetitive elements in the genome appear to follow this pattern, enabling temporally regulated functions, albeit with varied dynamics[2, 3]. The D4Z4 repeat, one of the largest tandem arrays, is located in the subtelomeric regions of chromosomes 4q and 10q and exhibits pronounced differences in DNA methylation across cellular contexts. The D4Z4 region is strongly hypomethylated in sperm and during pre-implantation development but adopts a repressive chromatin state characterized by DNA hypermethylation and heterochromatic histone modifications such as H3K9me3 in most differentiated somatic tissues[4, 5]. Consistent with this, *DUX4*, encoded in the distal unit of the 4q D4Z4 repeat, is transiently expressed during early embryonic development but repressed in most somatic tissues[6, 7]. Although aspects of the cell-state-specific D4Z4 epigenome have been characterized, when and how its repressive state is established during human development remain unclear.

Epigenetic dysregulation at the D4Z4 region is a central molecular hallmark of facioscapulohumeral muscular dystrophy (FSHD, OMIM #158900), one of the most common inherited muscular dystrophies[8]. FSHD1 is associated with contraction of the D4Z4 repeat array, whereas FSHD2 is commonly associated with pathogenic variants of the epigenetic regulators *SMCHD1*, *DNMT3B*, and *LRIF1*[9–12]. Importantly, disease manifestation requires a permissive 4qA haplotype. The major 4q D4Z4 haplotypes differ in the sequence distal to the repeat array: the 4qA haplotype contains a functional polyadenylation signal that stabilizes transcripts derived from the distal *DUX4* gene, whereas the 4qB haplotype is generally non-permissive for pathogenic *DUX4* expression[13]. Thus, the pathogenic consequence of D4Z4 de-repression depends on not only the epigenetic state of the repeat array, but also its haplotype. Nevertheless, both forms result in DNA hypomethylation and H3K9me3 loss in the D4Z4 repeat, leading to aberrant *DUX4* expression in skeletal muscle[14, 15]. These genetic features suggest that both the D4Z4 repeat and trans-acting epigenetic regulators contribute to D4Z4 repression. As each D4Z4 repeat unit (RU) is approximately 3.3 kb and is tandemly repeated to form arrays extending over tens to more than one hundred kilobases, conventional short-read approaches have difficulty resolving individual arrays and their epigenetic states[16]. Long-read sequencing provides an opportunity to overcome this limitation by resolving individual DNA molecules across multiple RUs while simultaneously detecting base modifications[17–21]. In this way, D4Z4 repeat architecture can be linked to DNA methylation state at single-molecule resolution. The molecular machinery governing repression of the D4Z4 region has been studied primarily in somatic cells. Locus-specific proteomics in human myoblasts identified multiple D4Z4-associated proteins involved in maintaining *DUX4* repression[22]. SMCHD1 loss affects H3K9me3-associated D4Z4 heterochromatin in human myogenic cells but does not reproduce the D4Z4 DNA hypomethylation of FSHD2[23]. Although previous studies have implicated SMCHD1 in D4Z4 DNA methylation during somatic cell reprogramming to pluripotency[24], its role in the establishment of D4Z4 methylation during early developmental epigenetic remodeling remains unclear.

Beyond local chromatin regulatory mechanisms, organization of the repressive genome is also shaped by higher-order nuclear architecture. The nucleolar periphery represents such a repressive environment, as nucleolus-associated domains (NADs) are enriched in heterochromatic genomic regions[25]. Nucleolin, a major nucleolar protein, has been identified by locus-specific proteomics as a component of a D4Z4-bound repressor complex and as a D4Z4-associated protein[22, 26], suggesting a potential link between D4Z4 and the nucleolus. Recent studies have also implicated nucleolar dysfunction in FSHD, showing that the accumulation of FRG2 family long noncoding RNAs in the nucleolus impairs rRNA transcription and protein synthesis[27]. However, despite these links between nucleolar dysfunction and FSHD pathogenesis, the spatial relationship between the D4Z4 region itself and the nucleolus remains poorly understood.

Human pluripotent stem cell state transitions provide a potential framework to reconstruct the developmental process. Naïve pluripotent stem cells capture key molecular and epigenetic features of the pre-implantation epiblast, including global DNA hypomethylation, whereas transition toward the primed state recapitulates aspects of post-implantation epiblast development and is accompanied by extensive de novo DNA methylation[28–30]. We therefore reasoned that the naïve-to-reprimed transition could provide a tractable system in which D4Z4 repression is re-established, enabling us to not only determine when FSHD-associated epigenetic abnormalities first emerge, but also identify the mechanisms responsible for successful establishment of D4Z4 repression.

Here, we show that a human naïve-to-reprimed conversion of induced pluripotent stem cells (iPSCs) captures the establishment of the repressive D4Z4 epigenome. Moreover, this system can be applied to FSHD patient-derived cells and genetically corrected isogenic controls to identify disease-associated defects. We found that DNA methylation and H3K9me3 were established in the D4Z4 region during repriming of non-FSHD cells, whereas this process was impaired in FSHD cells. Notably, these epigenetic abnormalities were already present while *DUX4* remained transcriptionally silent, whereas aberrant *DUX4* expression became apparent only after myogenic differentiation, suggesting that defective establishment of D4Z4 repression represents an early disease-associated event that precedes muscle lineage-dependent *DUX4* activation. Haplotype-resolved long-read analysis revealed distinct DNA methylation dynamics among individual D4Z4 arrays during repriming. We then used the developmental model to investigate the mechanisms underlying the establishment of D4Z4 repression, using locus-specific proteomics, spatial imaging, and gene silencing. These analyses identified altered subnuclear D4Z4 localization and nucleolar association as an additional regulatory layer, and perturbation of the nucleolar protein nucleophosmin 1 (NPM1) altered D4Z4 localization and delayed DNA methylation. Finally, genetic disruption of *SMCHD1* strongly impaired DNA methylation across D4Z4 arrays, supporting a critical role for SMCHD1 in this process. Together, our findings reveal that FSHD-associated epigenetic dysregulation emerges during developmental D4Z4 repression and identify D4Z4 repeat architecture, SMCHD1 function, and nuclear organization as partially independent layers that shape this process.

## MATERIAL AND METHODS

### Reagents

Reagents, antibodies, kits, and specialized instruments used in this study are described in the corresponding subsections of Materials and Methods. Detailed information on nucleotide sequence and antibodies is provided in Supplementary Table S4 and S5.

### Human iPSC Lines

Human iPSC lines derived from a non-FSHD donor and patients with FSHD1 or FSHD2 were used in this study. The non-FSHD control line was 414C2[31]. The FSHD1 iPSC line was derived from a patient carrying a contracted D4Z4 array consisting of 3 RUs on a permissive 4qA allele[32].

Two independent FSHD2 patient-derived iPSC lines with distinct *SMCHD1* mutations and D4Z4 repeat lengths were used. FSHD2#1 carried a 9-RU D4Z4 array on the 4qA allele and a heterozygous nonsense mutation in *SMCHD1* (c.1819A>T, p.Lys607Ter)[33]. Its *SMCHD1*-corrected isogenic control (FSHD2#1_IC) was previously generated by CRISPR/Cas9-mediated genome editing using a single-stranded oligodeoxynucleotide as a donor template[34]. FSHD2#2 carried a 12-RU D4Z4 array on the 4qA allele and a heterozygous *SMCHD1* mutation comprising a 15-bp deletion, resulting in an in-frame deletion of five amino acids. Its *SMCHD1*-corrected isogenic control (FSHD2#2_IC) was generated by CRISPR/Cas9-mediated genome editing as previously described[32]. Information about cell lines is listed in Table S1.

### Human iPSC Culture

Primed human iPSCs were maintained under feeder-free conditions on culture plates coated with Easy iMatrix-511 (Nippi, Tokyo, Japan) in StemFit AK02N (Ajinomoto, Tokyo, Japan) medium at 37 °C in a humidified atmosphere containing 5% CO_2_. The culture medium was replaced every other day. For passaging, cells were washed with phosphate-buffered saline (PBS) (Nacalai Tesque, Kyoto, Japan) and dissociated using Accutase (Nacalai Tesque, Kyoto, Japan). Dissociated cells were replated onto Easy iMatrix-511-coated culture plates in StemFit AK02N supplemented with 10 μM Y-27632 (Nacalai Tesque, Kyoto, Japan). Y-27632 was removed by medium replacement on the following day.

Naïve human iPSCs were maintained on mitomycin C-treated mouse embryonic fibroblast (MEF) feeder cells in PXGL medium under hypoxic conditions (5% O_2_ and 5% CO_2_) at 37 °C. Commercially obtained MEFs (Lonza, Basel, Switzerland, Cat. No. M-FB-481) were expanded and subsequently mitotically inactivated by treatment with mitomycin C (Nacalai Tesque) before use as feeder cells. Naïve iPSCs were dissociated using Accutase for passaging and replated onto freshly prepared MEF feeder cells. The composition of PXGL medium is described below.

### Chemical Reset of Primed iPSCs to Naïve iPSCs

Primed iPSCs (1–2 × 10^5^ cells) were seeded onto MEFs in DMEM/Ham’s F-12 (Nacalai Tesque) supplemented with 20% KnockOut Serum Replacement (KSR) (Thermo Fisher Scientific, Waltham, MA, USA), 1× non-essential amino acids (Nacalai Tesque), 4 ng/mL bFGF (Oriental Yeast Co., Ltd., Tokyo, Japan), and 10 μM Y-27632. After 24 h, the medium was replaced with the same formulation without Y-27632. Primed human iPSCs were chemically reset to naïve pluripotency as previously described[35], with some modifications. Briefly, primed iPSCs were cultured in chemical resetting medium 1, consisting of NDiff 227 medium (Takara Bio, Kusatsu, Japan) supplemented with 1 μM PD0325901 (TOCRIS, Bristol, UK), 0.1 mM valproic acid (Sigma-Aldrich, St. Louis, MO, USA), 10 ng/mL human leukemia inhibitory factor (Peprotech, Cranbury, NJ, USA), and 10 μM Y-27632, for 72 h. Then, cells were cultured in PXGL medium consisting of NDiff 227 supplemented with 1 μM PD0325901, 2 μM XAV939 (Sigma-Aldrich), 2 μM Gö6983 (TOCRIS), and 10 ng/mL human leukemia inhibitory factor. Naïve iPSCs were expanded and maintained in PXGL medium on mitomycin C-treated MEF feeder cells at 37 °C under hypoxic conditions (5% O_2_ and 5% CO_2_).

### Repriming of Naïve iPSCs

Naïve iPSCs maintained in PXGL medium on MEF feeder cells were dissociated using Accutase and replated at 1 × 10^5^ cells per well onto Easy iMatrix-511-coated six-well plates under feeder-free conditions. Cells were cultured in StemFit AK02N medium supplemented with 10 μM Y-27632. This initial transition from naïve to feeder-free primed culture conditions was defined as RP1. Thereafter, cells were serially passaged every 4–5 days. At each subsequent passage, cells were dissociated using Accutase and replated at 2 × 10^4^ cells per well onto Easy iMatrix-511-coated six-well plates in StemFit AK02N medium supplemented with 10 μM Y-27632. At RP3 and RP6, cells were collected for downstream analyses.

### Generation of Doxycycline-inducible MyoD iPSC Lines

A doxycycline-inducible MyoD expression system was introduced into iPSCs during the repriming process. Around RP3, cells were co-transfected with a tetracycline-inducible MyoD piggyBac vector and a piggyBac transposase expression vector by electroporation using a NEPA21 electroporator (Nepa Gene, Ichikawa, Japan). Next, cells were cultured in StemFit AK02N medium supplemented with 10 μM Y-27632 for 2 days. Cells were subsequently selected with 0.5 μg/mL puromycin (FUJIFILM Wako, Osaka, Japan) for one passage. The resulting doxycycline-inducible MyoD iPSC populations were maintained under the repriming culture conditions described above and used for subsequent myogenic differentiation.

### Generation of *SMCHD1* KO iPSCs

*SMCHD1*-KO iPSCs were generated from non-FSHD primed iPSCs using a CRISPR/Cas9 system based on the pX330 vector. Vector details are described in the plasmid construction section. Plasmids encoding Cas9 and an sgRNA targeting *SMCHD1* were transfected into primed iPSCs using Lipofectamine Stem Transfection Reagent (Thermo Fisher Scientific) according to the manufacturer’s instructions. Two days after transfection, cells were subjected to puromycin selection for 2 days, followed by clonal isolation to establish single-cell-derived clones. *SMCHD1*-KO clones were validated at the genomic, transcript, and protein levels. Genomic alterations at the CRISPR/Cas9-targeted site were determined by Sanger sequencing. *SMCHD1* transcript levels were assessed by quantitative reverse-transcription PCR (RT-qPCR), and loss of SMCHD1 protein was confirmed by western blotting. In addition, long-read sequencing was performed to determine the full-length sequence of the *SMCHD1* locus and to characterize the genomic insertion site. Validated *SMCHD1*-KO clones were subsequently converted to the naïve pluripotent state and reprimed using the same procedures described above.

### Myogenic Differentiation

Doxycycline-inducible MyoD iPSCs were seeded at 1–1.5 × 10^5^ cells per well onto Matrigel (Corning, Corning, NY, USA)-coated six-well plates in StemFit AK02N medium supplemented with 10 μM Y-27632. After 24 h, the medium was replaced with DMEM/F-12 (Thermo Fisher Scientific) supplemented with 20% KSR, 2-mercaptoethanol (Nacalai Tesque), and non-essential amino acids. After 24 h, myogenic differentiation was initiated by the addition of doxycycline (LKT Laboratories, St. Paul, MN, USA) (2 μg/mL). On the following day, the medium was changed to α-MEM (Nacalai Tesque) supplemented with 5% KSR, 2-mercaptoethanol, and doxycycline, and cells were cultured for an additional 3 days. Subsequently, cells were cultured in α-MEM supplemented with 5% KSR, 2-mercaptoethanol, 10 ng/mL insulin-like growth factor 1 (Peprotech), and 5 μM SB431542 (FUJIFILM Wako) for 2 days, after which RNA was extracted from differentiated cells.

### RNA Extraction and RT-qPCR

Total RNA was extracted using the ReliaPrep RNA Cell Miniprep System (Promega, Madison, WI, USA) according to the manufacturer’s instructions. For reverse transcription, 100 ng total RNA was used for cDNA synthesis with the ReverTra Ace qPCR RT Master Mix (FSQ-201; TOYOBO, Osaka, Japan) according to the manufacturer’s instructions. qPCR was performed using the Power SYBR Green PCR Master Mix (Thermo Fisher Scientific) with gene-specific primers, and relative gene expression levels were normalized to *GAPDH* as an internal control. Primer sequences used in this study are listed in Table S4.

To detect full-length *DUX4* transcripts (*DUX4*-FL), qPCR was performed using *DUX4*-FL-specific primers. Amplification comprised 54 cycles, with each cycle consisting of 95 °C for 30 s and 62 °C for 45 s. *DUX4* expression levels were normalized to *GAPDH*. Relative gene expression levels were calculated using an efficiency-corrected ΔΔ^Ct^ method. Specifically, relative expression was determined according to the following equation: (1/(1+0.01×E))^(Ct_sample_-Ct_control_)^, where *E* represents amplification efficiency. Amplification efficiencies were determined in advance using a standard curve generated using serial dilutions of template DNA.

### Bisulfite Sequencing of the D4Z4 Repeat

After extraction, 500 ng genomic DNA was subjected to bisulfite conversion using the EpiTect Bisulfite Kit (QIAGEN, Hilden, Germany) according to the manufacturer’s instructions. Bisulfite-converted DNA was amplified by nested PCR using 2× GoTaq Green Master Mix (Promega) with primers targeting the D4Z4 repeat region. PCR products were cloned into the pMD20-T vector (Takara Bio) using the 2× Ligation Mix (Takara Bio) according to the manufacturer’s instructions. After transformation, individual bacterial colonies were picked and subjected to Sanger sequencing. DNA methylation patterns were quantified using QUMA online software (http://quma.cdb.riken.jp/index_j.html) with the following parameters: upper limit of unconverted CpHs = 5, lower limit of percent converted CpHs = 95.0, upper limit of alignment mismatches = 30, lower limit of percent identity = 90. Primer sequences are listed in Table S4.

### 4qA-specific Bisulfite Sequencing

To assess DNA methylation specifically at the distal D4Z4 unit on the permissive 4qA allele, the same bisulfite-converted genomic DNA described above was subjected to a separate nested PCR using 4qA-specific primers. PCR amplification was performed using 2× GoTaq Green Master Mix. PCR products were cloned into the pMD20-T vector using the 2× Ligation Mix, and individual clones were analyzed by Sanger sequencing. DNA methylation levels were quantified using QUMA. Primer sequences are listed in Table S4.

### ChIP

Cells were washed with PBS and detached using Accutase before fixation with 1% formaldehyde (Nacalai Tesque) for 10 min at room temperature. Cross-linking was quenched by the addition of glycine (Nacalai Tesque) to a final concentration of 125 mM. Fixed cells were washed three times with ice-cold PBS supplemented with a protease inhibitor cocktail (Nacalai Tesque) and resuspended in LB1 buffer (50 mM HEPES, 140 mM NaCl, 1 mM EDTA, 10% glycerol, 0.5% NP-40, 0.25% Triton X-100, and protease inhibitors). After incubation for 10 min at 4 °C with rotation, nuclei were pelleted by centrifugation at 1,300 × *g* for 5 min at 4 °C, resuspended in LB2 buffer (10 mM Tris-HCl, 200 mM NaCl, 1 mM EDTA, 0.5 mM EGTA, and protease inhibitors), and incubated for 10 min at room temperature with rotation. After centrifugation at 1,300 × *g* for 5 min at 4 °C, nuclei were lysed in LB3 buffer (10 mM Tris-HCl, 100 mM NaCl, 1 mM EDTA, 0.5 mM EGTA, 0.1% sodium deoxycholate, 0.5% N-lauroylsarcosine, and protease inhibitors). Chromatin was fragmented by sonication using a Bioruptor (Diagenode, Liège, Belgium) at high intensity for 10 cycles of 30 s ON and 30 s OFF, yielding an average DNA fragment size of 200–500 bp, as confirmed using an Agilent 4200 TapeStation (Agilent Technologies, Santa Clara, CA, USA). For immunoprecipitation, chromatin corresponding to 1 × 10^6^ cells was used for H3K9me3 ChIP, whereas chromatin corresponding to 5 × 10^6^ cells was used to assess dCas9-FLAG enrichment. Ten percent of each chromatin sample was retained as input DNA. Lysates were incubated overnight at 4 °C with rotation with 2 μg anti-H3K9me3 antibody, 4 μg anti-FLAG antibody, or 4 μg control IgG. Immune complexes were captured with Dynabeads Protein G (Thermo Fisher Scientific) for 6 h at 4 °C with rotation. Beads were washed five times with ice-cold wash buffer (50 mM HEPES-KOH, 500 mM LiCl, 1 mM EDTA, 1% NP-40, and 0.7% sodium deoxycholate) and once with TE buffer containing 50 mM NaCl. Bound chromatin was eluted with elution buffer (50 mM Tris-HCl, 10 mM EDTA, and 1% SDS), and cross-links were reversed by incubation at 65 °C overnight in the presence of NaCl. Samples were sequentially treated with RNase A (Sigma-Aldrich) and proteinase K (Sigma-Aldrich), followed by ethanol precipitation. Purified ChIP DNA was resuspended in DNase-free water for downstream analysis. Antibody information is listed in Table S5.

### ChIP-qPCR

Purified ChIP DNA was analyzed by qPCR using primers designed to amplify sequences common to the D4Z4 repeat region. ChIP enrichment was calculated relative to the corresponding input DNA and expressed as percentage of input (% input). The promoter region of *GAPDH* served as a negative-control locus. Primer sequences are listed in Table S4.

### Plasmid Construction

PiggyBac-based plasmid vectors were used to generate stable iPSC lines expressing FLAG-tagged nuclease-deficient Cas9 (dCas9-FLAG) and D4Z4-targeting sgRNAs. To construct the dCas9-FLAG vector, the original piggyBac dCas9 plasmid[36] was digested with EcoRI (Takara Bio) and AgeI (New England Biolabs, Ipswich, MA, USA), and an oligonucleotide encoding a 3×FLAG tag was inserted at the C-terminus of dCas9. The resulting dCas9-FLAG construct contained a neomycin-resistance cassette for drug selection. The D4Z4-targeting sgRNA vector was generated by modifying the piggyBac vector pPV-H1-ccdB-mEF1α-RiH (Addgene plasmid #100598). The vector was linearized with BbsI (New England Biolabs), and an oligonucleotide duplex encoding the D4Z4-targeting sgRNA sequence was ligated into the vector. The resulting sgRNA construct contained a hygromycin-resistance cassette. The sgRNA sequences used in this study are listed in Table S4. To generate *SMCHD1* KO cells, the Cas9/gRNA all-in-one vector was used. The sgRNA was designed as described previously[37]. Briefly, a 20-bp+PAM sequence was selected according to the higher on-target and off-target scores using the CRISPR Benchling software tool (https://www.benchling.com/crispr/). For higher cutting efficiency, the first two 5’ bases within the 20 bp were removed, a guanine nucleotide was added at the first position of the sequence, and a restriction site for BbsI (R0539L; New England Biolabs) was added to the beginning of the sgRNA for cloning purposes. Its complementary oligonucleotides were synthesized (Sigma), annealed, and cloned into the Cas9/gRNA all-in-one vector.

### Generation of Stable dCas9-FLAG/sgRNA iPSC Lines

To generate iPSC lines stably expressing dCas9-FLAG and D4Z4-targeting sgRNAs, the dCas9-FLAG piggyBac vector and the sgRNA piggyBac vector were co-electroporated into iPSCs together with a piggyBac transposase expression vector using a NEPA21 electroporator. After electroporation, cells were cultured in StemFit AK02N medium supplemented with 10 μM Y-27632 for 2 days. Cells were then subjected to dual drug selection using 100 μg/mL G418 (FUJIFILM Wako) and 50 μg/mL hygromycin B (Nacalai Tesque) for two passages. Surviving cells were expanded as bulk populations and maintained under the primed iPSC culture conditions described above. Stable expression and locus-specific recruitment of dCas9-FLAG to the D4Z4 repeat region were validated by anti-FLAG ChIP-qPCR prior to downstream experiments.

### Chromatin Preparation for enChIP

Chromatin samples for enChIP were prepared following the ChIP protocol described above. For each enChIP experiment, 1 × 10^7^ cells were cross-linked with 1% formaldehyde for 10 min at room temperature, after which cross-linking was quenched with 125 mM glycine. Fixed cells were sequentially processed using LB1, LB2, and LB3 buffers as described above. Chromatin was fragmented by sonication using a Bioruptor under high-power conditions for 15 cycles of 30 s ON and 30 s OFF, yielding DNA fragments with an average size of 1,000–1,500 bp, as confirmed using an Agilent 4200 TapeStation. The fragmented chromatin was subsequently subjected to enChIP.

### enChIP

Fragmented chromatin corresponding to 1 × 10^7^ cells was incubated overnight at 4 °C with rotation with Dynabeads Protein G pre-bound to 7.5 μg anti-FLAG antibody. In parallel, 7.5 μg IgG was used for control immunoprecipitation. After immunoprecipitation, the beads were sequentially washed with low-salt buffer (20 mM Tris-HCl, pH 8.0, 2 mM EDTA, 150 mM NaCl, 1% Triton X-100, and 0.1% SDS), high-salt buffer (20 mM Tris-HCl, pH 8.0, 2 mM EDTA, 500 mM NaCl, 1% Triton X-100, and 0.1% SDS), LiCl buffer (10 mM Tris-HCl, pH 8.0, 1 mM EDTA, 0.25 M LiCl, 0.5% IGEPAL CA-630, and 0.5% sodium deoxycholate), and TBS containing 0.1% IGEPAL CA-630 (50 mM Tris-HCl, pH 7.5, and 150 mM NaCl). Target chromatin complexes were eluted by incubation with 200 μg/mL 3×FLAG peptide (Sigma-Aldrich) in TBS containing 0.1% IGEPAL CA-630 at 37 °C for 20 min. Elution was performed twice, and the two eluates were combined for downstream protein preparation.

### Protein Preparation for MS

Proteins in the combined enChIP eluates were precipitated with isopropanol in the presence of sodium acetate and glycogen at −20 °C overnight. Protein precipitates were collected by centrifugation, washed with 70% ethanol, and resuspended in SDS sample buffer. Cross-links were reversed by heating at 100 °C for 30 min. The resulting protein samples were subjected to MS and subsequent proteomic data analysis as described below.

### Sample Preparation for MS

Briefly, 30 μL of each eluate were mixed with 120 μL lysis buffer containing 12 mM sodium deoxycholate, 12 mM sodium lauroyl sarcosinate, and 100 mM Tris-HCl (pH 9.0), and the resulting mixtures were denatured at 95 °C for 5 min. Disulfide bonds were reduced by adding tris(2-carboxyethyl)phosphine to a final concentration of 20 mM and heating the samples at 80 °C for 10 min, after which the liberated thiols were carbamidomethylated with 30 mM iodoacetamide for 30 min at room temperature in the dark. Proteins were then recovered by single-pot solid-phase-enhanced sample preparation (SP3)[38]. SP3 beads were prepared by combining hydrophobic and hydrophilic Sera-Mag SpeedBead carboxylate-modified magnetic particles (Cytiva) at a 1:1 (w/w) ratio, washing the mixture three times with water, and resuspending it in water at 15 μg solids/μL. Next, 20 μL of the bead slurry, followed by three sample volumes of ethanol, were added to each alkylated sample, and protein binding was allowed to proceed for 10 min at room temperature under mixing. The immobilized proteins were rinsed twice with 80% ethanol, resuspended in 100 μL of 50 mM Tris-HCl (pH 8.0), and subjected to on-bead digestion overnight at 37 °C with 1 μg Trypsin/Lys-C Mix (Promega). Digestion was terminated with 20 μL of 5% trifluoroacetic acid, and the released peptides were desalted on self-packed SDB-XC StageTips[39] and eluted in 40% acetonitrile with 0.5% trifluoroacetic acid. Peptide amounts were determined by a fluorometric peptide assay, and the eluates were dried down in a centrifugal evaporator and reconstituted in 4% acetonitrile with 0.5% trifluoroacetic acid immediately before injection.

### Nano-liquid Chromatography–tandem MS (nanoLC-MS/MS)

For each sample, 200 ng peptides were loaded, without trapping, onto an Aurora analytical column (IonOpticks; 250 mm × 75 μm i.d., 1.6 μm C18 particles) maintained at 50 °C and separated on a nanoElute 2 system (Bruker) coupled on-line to a timsTOF Pro mass spectrometer (Bruker) via a nano-electrospray source operated in positive-ion mode. Solvent A was 0.1% formic acid in water, and solvent B was 0.1% formic acid in acetonitrile. Peptides were eluted at a constant flow rate of 400 nL/min over a 120-min program in which solvent B was raised from 2% to 17% over 60 min, to 25% over the following 30 min, to 37% over the next 10 min, and to 80% over another 10 min, before being held at 80% for the final 10 min. Capillary voltage was 1,500 V, and the ion-transfer interface was heated to 180 °C. Spectra were acquired in data-independent mode using parallel accumulation–serial fragmentation (diaPASEF)[40]. MS1 spectra were recorded from *m/z* 200 to 1,200, and precursors were sampled with 11 isolation windows of 15 *m/z* each, covering an ion mobility (1/K0) range of 0.75–1.33 V·s/cm^2^, amounting to a total cycle time of 1.03 s.

### Protein Identification and Quantification

The diaPASEF raw files were processed with DIA-NN version 1.9[41]. An in silico spectral library was first predicted from a FASTA file comprising the human entries in UniProtKB/Swiss-Prot (release 2024_02; 42,527 entries), supplemented with manually curated isoform and common-contaminant sequences (381 entries), with deep-learning-based prediction of fragment spectra, retention times, and ion mobilities. Library generation used Trypsin/P as the protease with at most one missed cleavage, N-terminal methionine excision, fixed carbamidomethylation of cysteine, and variable methionine oxidation and protein N-terminal acetylation. Peptides of 7–30 residues, precursor charge states of 1–4, a precursor *m/z* range of 300–1,800, and a fragment *m/z* range of 200–1,800 were considered. Within each dataset, raw files were subsequently processed together in a single batch: a spectral library was generated empirically from the DIA data during the first pass and used to re-analyze the same runs, with peptidoform scoring and heuristic protein grouping enabled and mass accuracies determined automatically by DIA-NN from the first run of the experiment. Protein inference was performed using proteotypic peptides only. Quantification was performed using QuantUMS, and protein-group quantities from the DIA-NN protein-group matrix (report.pg_matrix.tsv) were used for downstream analysis. Identifications were filtered to a false discovery rate of 1% at both precursor and protein-group levels, and entries annotated as potential contaminants were removed before downstream analysis.

### Proteomic Data Analysis

For proteomic analysis, protein abundance data obtained by MS were processed using Perseus software[42]. Proteins detected in at least two of three biological replicates in at least one experimental group were retained for downstream analyses. For proteins detected in two of three biological replicates (reprimed), the missing value in the remaining replicate was imputed using the lower of the two observed abundance values. To account for potential differences in recovered D4Z4-associated chromatin among samples, including those arising from differences in D4Z4 repeat copy number and chromatin accessibility, protein abundance values were normalized to the summed abundance of detected histone proteins in each sample. Histone-based normalization has been used previously in chromatin proteomics to account for variation in chromatin recovery between experiments[43]. Histone-normalized protein abundance values were used for all subsequent analyses. PCA was performed in R. Prior to PCA, histone-normalized protein abundance values were transformed as log2(x + 1). Proteins within the top 10% of positive and negative loadings for PC1 and PC2 were separately subjected to GO enrichment analysis using the enrichGO function in the clusterProfiler R package. Human gene annotations were obtained from the org.Hs.eg.db annotation package, and all proteins retained in the MS dataset were used as the background universe. GO terms with a false discovery rate < 0.05 were considered significantly enriched. To quantify the relative association of nucleolar proteins with D4Z4, proteins annotated to the GO Cellular Component term “nucleolus” (GO:0005730) were extracted from the MS dataset. For each nucleolar protein, histone-normalized abundance values were standardized across samples by z-score transformation. A nucleolar protein score was calculated for each biological replicate as the mean z-score across the detected nucleolar proteins. Nucleolar protein scores at RP6 were compared between non-FSHD, FSHD2#1, and FSHD2#1 isogenic control cells using one-way analysis of variance (ANOVA) followed by Tukey’s honestly significant difference test for multiple comparisons.

### CRISPR-based Imaging of the D4Z4 Locus

CRISPR-based imaging[44] of the D4Z4 locus was performed using ribonucleoprotein (RNP) complexes consisting of target-specific CRISPR RNA (crRNA; Integrated DNA Technologies (IDT), Coralville, IA, USA), fluorescently labeled *trans*-activating CRISPR RNA (tracrRNA; IDT), and recombinant nuclease-deficient Cas9 (dCas9) protein (IDT). crRNAs targeting the D4Z4 repeat or the adjacent p13E-11 region were annealed with ATTO550- or ATTO488-labeled tracrRNA, respectively, by incubation at 95 °C for 5 min, followed by gradual cooling to room temperature. The resulting gRNA duplexes were incubated with recombinant dCas9 protein at room temperature for 15 min to form RNP complexes. Approximately 5 × 10^5^ cells were resuspended in Opti-MEM (Thermo Fisher Scientific) and electroporated with the RNP complexes using a NEPA21 electroporator and poring pulses of 150 V. Pulse width was 5 ms, and the interval was 50 ms for three pulses, followed by transfer pulses of 10 V with a pulse width of 2 ms and an interval of 50 ms for five pulses. After electroporation, cells were cultured in medium supplemented with 10 μM Y-27632 and seeded onto eight-well chamber slides (IWAKI, AGC Techno Glass, Shizuoka, Japan). Six hours after electroporation, cells were fixed with 4% paraformaldehyde for 10 min at room temperature and subjected to immunofluorescence staining. Nucleoli were visualized using an anti-NPM1/B23 antibody (Proteintech, Rosemont, IL, USA) followed by an Alexa Fluor-conjugated secondary antibody (Thermo Fisher Scientific). In experiments involving siRNA-mediated NPM1 depletion, an anti-nucleolin/C23 antibody (Proteintech) was used as the nucleolar marker instead of NPM1. Nuclei were counterstained with DAPI (Nacalai Tesque). Fluorescence images were acquired using an FV3000 confocal laser scanning microscope (Olympus, Tokyo, Japan) equipped with a 100× oil-immersion objective and 2× digital zoom. All localization analyses were performed using two-dimensional images.

### Image Analysis and Classification of D4Z4 Subnuclear Localization

Fluorescence images were analyzed using Fiji/ImageJ. Nuclear regions were segmented based on DAPI staining and nucleolar ones based on NPM1 immunofluorescence or, in NPM1-depletion experiments, nucleolin immunofluorescence. D4Z4-associated loci were identified based on colocalization of signals from D4Z4-targeting ATTO550 and p13E-11-targeting ATTO488 channels within the nuclear region. Two-dimensional distance maps were independently generated from the nuclear periphery and nucleolar boundaries. For each D4Z4-associated signal, the minimum distance to the nuclear periphery and to the nearest nucleolar boundary was determined from the corresponding distance maps. Signals located within 1 μm of the nuclear periphery were classified as lamina-associated, whereas those located within 1 μm of a nucleolar boundary were classified as nucleolus-associated. Signals located more than 1 μm from both structures were classified as nucleoplasmic. When a signal was located within 1 μm of both the nuclear periphery and a nucleolar boundary, it was assigned to the compartment with the shorter measured distance. The proportions of D4Z4-associated signals classified as lamina-associated, nucleolus-associated, or nucleoplasmic were compared among experimental groups using a chi-square test. Four independent biological replicates (n = 4) were analyzed for each condition, and the total number of D4Z4-associated signals pooled across the four biological replicates is indicated in the corresponding figure legends.

### siRNA Knockdown

*NPM1* expression was depleted using two independent Silencer Select siRNAs targeting *NPM1* (siNPM1-2 and siNPM1-3; Thermo Fisher Scientific). A Silencer Select non-targeting siRNA was used as a negative control. siRNAs were transfected at a final concentration of 10 nM using Lipofectamine RNAiMAX (Thermo Fisher Scientific) according to the manufacturer’s instructions. For NPM1 depletion during the repriming time-course experiments, cells were seeded at 1 × 10^5^ cells per well in six-well plates. NPM1 depletion was initiated in naïve iPSCs and maintained throughout repriming by repeated siRNA transfection every 2 days. Cells were passaged every 5 days and collected at the indicated RPs for downstream analyses. For NPM1 depletion followed by myogenic differentiation, siNPM1-2 and siNPM1-3, which showed comparable knockdown efficiencies, were mixed at an equal ratio and used as a combined siNPM1 treatment. Reprimed iPSCs were subjected to myogenic differentiation using the doxycycline-inducible MyoD system described above. The combined siNPM1 or siCtrl was transfected on day 2 of myogenic differentiation, and cells were harvested on day 8 for downstream analyses. siRNA details are listed in Table S5.

### Capillary Western Blotting

Protein expression was analyzed by automated capillary-based western blotting using the Wes system (ProteinSimple, San Jose, CA, USA). Cells were lysed in Cell Lysis Buffer (Nacalai Tesque), and samples were prepared according to the manufacturer’s instructions. Capillary electrophoresis and immunodetection were performed using the 12–230 kDa separation module according to the manufacturer’s protocol. NPM1 was detected with an anti-NPM1/B23 antibody (Proteintech) at a 1:50 dilution. TBP was detected with an anti-TBP antibody (Cell Signaling Technology, Danvers, MA, USA) at a 1:50 dilution and used as a loading control. Chemiluminescence signals were acquired and analyzed using Compass for Simple Western software (ProteinSimple). NPM1 levels were normalized to the corresponding TBP signal.

### Western Blotting

Cells were lysed in Cell Lysis Buffer (Nacalai Tesque), and protein concentrations were determined prior to electrophoresis. Equal amounts of protein were separated by SDS-PAGE (Thermo Fisher Scientific) and transferred onto a membrane. Membranes were blocked and incubated with primary antibodies against SMCHD1 (Novus Biologicals, Centennial, CO, USA) and TBP (Cell Signaling Technology), followed by incubation with the appropriate secondary antibodies. Protein signals were detected using a chemiluminescence-based detection system. TBP was used as a loading control.

### Public Data Analysis

#### D4Z4 Local-reference DNA Methylation Estimation

Raw whole-genome bisulfite sequencing (WGBS) and RRBS reads were trimmed using Trim Galore (v0.6.10) with the --quality 20 and --length 20 options to remove adapter sequences and low-quality bases, and with the --rrbs option for RRBS libraries. Trimmed reads were mapped to the T2T CHM13v2.0 reference genome using Bismark (v0.24.2) with Bowtie2 and the parameters -N 0 and -L 20. For WGBS data, PCR duplicates were removed from Bismark alignments using deduplicate_bismark. For locus-specific methylation analysis, reads overlapping chr4 D4Z4 (chr4:193433179–193544244) and chr10 D4Z4 (chr10:134615668–134727167) in the original reference genome were extracted from Bismark-aligned BAM files using samtools. The extracted region of interest (ROI) BAMs were coordinate-sorted, indexed, and then name-sorted before conversion back to FASTQ. For paired-end libraries, read pairs were recovered as separate R1 and R2 FASTQ files. The extracted ROI reads were then remapped to a custom local reference genome containing a D4Z4 KpnI 1-RU and subsequent pLAM sequence using Bismark. Remapping was performed with a relaxed alignment score threshold (--score_min L,0, -0.2) to allow mapping of reads with limited sequence divergence from the custom reference. After remapping, methylation calls were extracted using bismark_methylation_extractor, with bedGraph and Bismark coverage output generation enabled. Bismark coverage files from samples assigned to the same category were merged within the custom local ROI by summing methylated and unmethylated read counts at identical CpG coordinates. Condition-level CpG methylation percentages were recalculated from the summed counts from all samples in each condition and exported as Bismark-format coverage files. Condition-level local ROI methylation profiles were analyzed using a custom R script, with which CpG positions were first extracted from the custom reference sequence, Bismark coverage files for each condition were loaded, and CpG-level coverage summaries and coverage QC plots were generated across the custom reference. Usable CpG regions were defined as CpG sites covered at least once in more than half of the conditions analyzed. Adjacent CpG sites were merged into a single region when separated by ≤ 100 bp. Regional methylation was calculated as the coverage-weighted percentage of methylated CpG calls within each region: 100 × (total methylated CpG counts) / (total CpG coverage within each region). Regions were retained for visualization when they contained at least five CpGs and had total regional coverage of at least 10 reads in more than half of the conditions. All data used in this analysis are listed in Table S6.

### NAD-seq Data Analysis

Publicly available NAD-seq datasets from naïve and primed human pluripotent stem cells[45] were reanalyzed. Raw paired-end FASTQ reads were trimmed using fastp (v1.3.3) with the parameters -q 20 -l 20 -w 12 --detect_adapter_for_pe and aligned to the T2T-CHM13v2.0 human reference genome using Bowtie2 (v2.5.1) with the parameters --no-mixed --no-discordant --very-sensitive -X 2000. Mapped reads were sorted and filtered using samtools (v1.19; -q 1 -F 2820). For each biological replicate, nucleolar DNA and whole-cell DNA signals were quantified in non-overlapping 10-kb genomic bins, and enrichment was calculated as the log2 ratio of nucleolar DNA to whole-cell DNA. Bins with log2 (Nucleolar DNA/Whole-cell DNA) > 0 were defined as NAD-positive and exported as BED files for downstream regional analyses. Regional NAD coverage was evaluated for D4Z4, rDNA, and a low-NAD reference region on chromosome 5 (chr5:157–158 Mb). Because short-read sequencing does not allow reliable discrimination between the highly homologous D4Z4 arrays on chromosomes 4 and 10, both chr4 and chr10 D4Z4 regions were included in the analysis. For rDNA, rDNA-containing regions on chromosomes 13, 14, 15, 21, and 22 were used. Each target region was divided into consecutive 10-kb bins and intersected with the replicate-specific NAD-positive BED files using bedtools intersect -u. A regional bin was considered NAD-positive when it overlapped with a NAD-positive 10-kb bin. The NAD-positive coverage ratio for each replicate was calculated as:

NAD-positive coverage (%) = number of NAD-positive 10-kb bins / total number of 10-kb bins in the region × 100.

Naïve and primed samples were analyzed independently for each biological replicate, and regional NAD-positive coverage values were compared across conditions. The analysis script used rDNA, D4Z4, and chr5:157–158 Mb BED files as the target regions and calculated the percentage of positive 10-kb bins for each replicate. All data used in the analysis are listed in Table S6.

### Ultra-long Nanopore Sequencing

Ultra-high molecular weight genomic DNA was extracted from approximately 6 × 10^6^ cells using the Monarch HMW DNA Extraction Kit for Tissue (#T3060; New England Biolabs). Briefly, cells were resuspended in PBS, lysed with Monarch HMW gDNA Tissue Lysis Buffer and Proteinase K, treated with RNase A, and subjected to protein separation. DNA was captured using Monarch DNA Capture Beads in the presence of isopropanol, washed with Monarch gDNA Wash Buffer, and eluted in Extraction Elution Buffer. Custom wide-bore pipette tips and gentle mixing were used throughout to minimize DNA shearing. Sequencing libraries were generated using the Ultra-Long DNA Sequencing Kit V14 (SQK-ULK114; Oxford Nanopore Technologies). Extracted ultra-high molecular weight DNA was subjected to the kit fragmentation reaction using the Fragmentation Mix diluted in FRA Dilution Buffer, followed by heat inactivation and rapid adapter addition. The adapter-ligated DNA was incubated at room temperature and precipitated with Precipitation Buffer, whereas Precipitation Star was used for compatible SQK-ULK114 batches. Libraries were eluted overnight before loading. Prepared libraries were sequenced on PromethION flow cells (FLO-PRO114M; Oxford Nanopore Technologies). Adaptive sampling mode was used to target D4Z4 associated regions (locations: chr4:193289332–193574945 (+), chr4:193389332–193674945 (-), chr10:134515848–134758134 (+), chr10:134615848–134858134 (-)); rDNA arrays (locations: chr22:4693796–5720660 (+), chr22:4793796–5820660 (-)); SST1/MER22 arrays (locations: chr19:38716128–38985540 (+), chr19:38816128–39085540 (-)); and the *SMCHD1* gene locus (locations: chr18:2711308–2960649 (+), chr18:2811308–3060649 (-)). The DNA library was mixed with Sequencing Buffer UL and Loading Solution UL, incubated at room temperature, and loaded onto a primed PromethION flow cell using the SQK-ULK114 loading reagents. When required, flow cells were washed using the Flow Cell Wash Kit XL (EXP-WSH004-XL; Oxford Nanopore Technologies) before reloading an additional library.

### Modified Basecalling and CpG Methylation Analysis

FAST5 files were converted to POD5 files when necessary. POD5 files were basecalled using GPU-enabled dorado (v2.0.1) with the model “dna_r10.4.1_e8.2_400bps_sup@v5.2.0” and the modified-bases model “dna_r10.4.1_e8.2_400bps_sup@v5.2.0_5mCG_5hmCG@v2,” producing modified-base BAM files. Initial alignment to the T2T CHM13v2.0 reference genome and haplotype analysis were performed using DUCKS4 (v1.1.0)[46]. For haplotype-phasing D4Z4 alleles of chr4 and chr10, based on output files including “FSHD_overview-statistics.csv” and read lists for each haplotype, one of the longest reads with “complete” status was manually selected and trimmed to generate local reference sequences for each chr4 and chr10 allele containing the full D4Z4 repeat and flanking markers. Reads classified as 4qA, 4qB, or chr10 underwent haplotype-phased alignment using the DUCKS4 “id2bam2meth” function with FASTA files of the corresponding allele-specific local reference sequences. For 4qA and 4qB, reads with at least one RU and either flanking marker, without gaps, were used. For chr10, RU counts were determined for the longer and shorter alleles; reads with more RUs than the shorter allele, with either flanking marker and no gaps, were assigned to the longer allele, whereas “complete” reads with the same RU count as the shorter allele were assigned to the shorter allele.

Primary alignments were extracted and sorted using samtools (v1.19). BAM files with 5-methylcytosine (5mC) modification data at CpG were then generated, retaining only the C+m tag within the MM tag, by running modkit modbam adjust-mods with the --ignore h option. Single-read methylation patterns and methylation frequencies were visualized for each haplotype using modbamtools (v4.8.0)[47] and IGV genome browser (v2.19.7). Methylation scores per RU were calculated using a custom Python script: each alignment was segmented into single-RU windows, and the average 5mC level per RU was computed only for RUs with full-length coverage in the read, excluding the most proximal and distal elements. For rDNA and SST1 arrays, alignments longer than 10 kb and covering the flanking sides of the array were selected among the initial alignments to the T2T CHM13v2.0 reference genome. Methylation frequency and individual alignments were visualized using modbamtools (v4.8.0). For annotations to arrays, bed files of corresponding repetitive regions and genomic markers were manually converted to GTF files.

### Statistical Analyses

Statistical analyses were performed in R and Microsoft Excel. Data are presented as the mean ± SEM of independent biological replicates unless otherwise indicated. Comparisons between two independent groups were performed using unpaired two-tailed Student’s *t*-tests. For comparisons among three or more groups involving a single experimental factor, one-way ANOVA followed by Tukey’s multiple-comparisons test was used. For experiments involving two experimental factors, two-way ANOVA followed by Tukey’s multiple-comparisons test was used. For bisulfite sequencing analyses, individual data points represent bacterial clone-derived sequences obtained from a single genomic DNA sample. Because individual bacterial clones were not considered independent biological replicates, no inferential statistical tests were performed on these data.

For CRISPR-based imaging analyses, D4Z4-associated signals obtained from four independent biological experiments were pooled and analyzed as categorical data. Differences in the distribution of D4Z4 signals among lamina-associated, nucleolus-associated, and nucleoplasmic compartments were assessed using chi-square tests. For comparisons involving multiple experimental groups, an overall chi-square test was followed by pairwise chi-square tests with Benjamini–Hochberg correction for multiple comparisons. Adjusted residual analysis was used to identify individual localization categories contributing to the overall differences, with absolute adjusted residual values > 1.96 considered significant. The total numbers of D4Z4-associated signals analyzed are indicated in the corresponding figure legends. For proteomic analyses, nucleolar protein scores were compared between non-FSHD, FSHD2#1, and FSHD2#1 isogenic control cells using one-way ANOVA followed by Tukey’s honestly significant difference test. GO enrichment analyses for both Biological Process and Cellular Component categories were performed as described above, and terms with a false discovery rate < 0.05 were considered significantly enriched. PCA and the visualization of representative proteins were treated as descriptive analyses and were not subjected to inferential statistical testing.

Outliers were assessed using Grubbs’ test where indicated. For the H3K9me3 ChIP-qPCR analysis shown in Fig. S6F one value in the siCtrl RP6 group was identified as an outlier by Grubbs’ test and excluded from subsequent statistical analysis. Unless otherwise indicated, P < 0.05 was considered statistically significant. Statistical tests and the numbers of biological replicates used for individual experiments are specified in the corresponding figure legends.

### Ethics Approval

This study was conducted with the approval of the Ethics Committee of the Graduate School of Medicine, Kyoto University, Kyoto University Hospital (approval number R91). Written informed consent was obtained from the patients according to the principles laid down in the Declaration of Helsinki. All procedures were performed according to the relevant guidelines and regulations approved by the Institutional Review Board at Kyoto University.

## RESULTS

### Establishment of Naïve iPSCs Harboring a Hypomethylated D4Z4 Region

To estimate D4Z4 DNA methylation dynamics during early human development, we re-analyzed published reduced representation bisulfite sequencing (RRBS) datasets from human embryos[1]. The D4Z4 region was hypomethylated in the inner cell mass of pre-implantation blastocysts and became hypermethylated in post-implantation embryos (Fig. 1A, S1A)[1, 48]. These dynamics prompted us to model D4Z4 epigenome establishment using an in vitro human peri-implantation pluripotency system.

**Figure 1.**
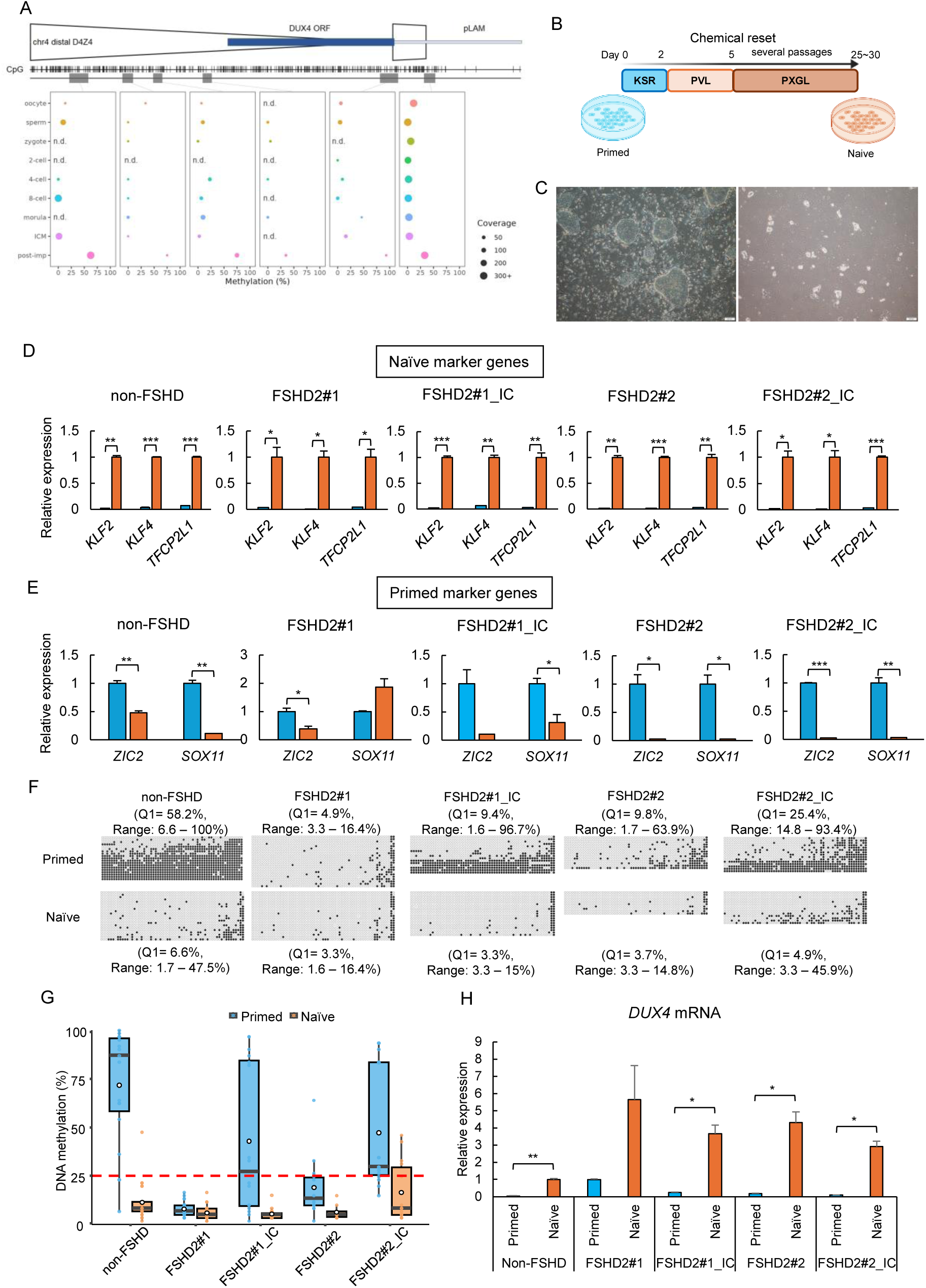
Conversion of human iPSCs from primed to naïve pluripotency recapitulates D4Z4 DNA hypomethylation. See also Supplementary Fig. S1. (A) DNA methylation profiles across the distal D4Z4 region obtained by re-analysis of publicly available RRBS data from human gametes and embryos1. DNA methylation levels are reported as percentages of methylated CpGs within the indicated D4Z4 regions. (B) Schematic overview of the chemical resetting protocol used to convert primed human iPSCs to naïve pluripotency. (C) Representative phase-contrast images of primed and naïve iPSCs. Scale bar, 200 μm. (D) Relative mRNA expression of naïve pluripotency marker genes *KLF2, KLF4*, and *TFCP2L1* in the indicated cell lines, determined by RT-qPCR. (E) Relative mRNA expression of primed pluripotency marker genes *ZIC2* and *SOX11* in the indicated cell lines, determined by RT-qPCR. Blue bars correspond to values in primed and orange bars to values in naïve cells. (F) Bisulfite sequencing analysis of DNA methylation at D4Z4 in primed and naïve iPSCs. Filled and open circles indicate methylated and unmethylated CpG sites, respectively. (G) Quantification of D4Z4 DNA methylation in primed and naïve iPSCs. Each point represents an individual bacterial clone-derived bisulfite sequence. Boxes indicate the interquartile range, center lines indicate the median, and whiskers indicate the range. (H) Relative *DUX4* mRNA expression in primed and naïve iPSCs, determined by RT-qPCR. Data in (D), (E), and (H) are presented as the mean ± SEM from three biological replicates. Statistical significance was assessed using two-tailed Student’s t-tests. *P < 0.05; **P < 0.01; ***P < 0.001; ns, not significant. Alt text: Multi-panel figure showing the establishment of naïve human iPSCs with hypomethylated D4Z4 repeats. Embryonic DNA methylation profiles, a pluripotency conversion schematic, colony morphology images, gene expression bar graphs, bisulfite sequencing patterns, and methylation box plots demonstrate D4Z4 hypomethylation and increased *DUX4* expression following naïve conversion.

We generated naïve iPSCs from conventional primed iPSCs using a chemically defined culture system (Fig. 1B)[28, 35]. We analyzed one non-FSHD control line, two FSHD2 patient-derived lines carrying heterozygous *SMCHD1* mutations, and their genetically repaired isogenic control lines[32, 34]. FSHD2 cells exhibit characteristic biallelic DNA hypomethylation at the D4Z4 regions owing to *SMCHD1* mutations[9], yielding a roughly homogeneous epigenomic background that circumvents the allele-specific complexity associated with the heterologous long- and short-repeat arrays typical of FSHD1[49]. Isogenic control lines possess identical genomic backgrounds except for the corresponding pathogenic mutations. The FSHD2#1 line carries 9 RUs on the pathogenic 4qA allele and a heterozygous nonsense mutation in *SMCHD1*[33]. The FSHD2#2 line carries 12 RUs on the 4qA allele and a heterozygous in-frame 15-bp deletion in *SMCHD1*[33]. In both cases, the isogenic control lines had these specific *SMCHD1* mutations repaired to the reference sequence (Table S1). After primed-to-naïve conversion, all lines acquired typical dome-shaped colony morphology and showed upregulation of naïve pluripotency markers, along with downregulation of primed markers (Fig. 1C–E).

We next examined D4Z4 DNA methylation by locus-specific bisulfite sequencing targeting the *DUX4* promoter region[50]. Non-FSHD cells were hypermethylated in the primed state but became hypomethylated after naïve conversion. FSHD2#1 and FSHD2#2 remained hypomethylated in both states, whereas the partially restored methylation observed in primed isogenic controls was reduced upon naïve conversion (Fig. 1F, G). Thus, naïve conversion generated a hypomethylated D4Z4 state across genetic backgrounds, consistent with the estimated pre-implantation state.

Because DNA methylation typically silences gene expression, and its loss in the D4Z4 region is closely linked to *DUX4* de-repression in FSHD1[49, 51], we next examined whether naïve state hypomethylation led to *DUX4* expression. In naïve iPSCs across all cell lines, *DUX4* expression increased (Fig. 1H), accompanied by upregulation of its downstream targets *ZSCAN4*, *MBD3L2*, and *TRIM43* (Fig. S1B–D). Together, these findings establish an in vitro pluripotency model that captures key features of the hypomethylated D4Z4 state preceding post-implantation de novo methylation.

### Defective Epigenetic Regulation of D4Z4 During Repriming of FSHD2 Cells Drives Ectopic *DUX4* Expression After Differentiation

To model the transition toward the post-implantation pluripotent state, naïve iPSCs were reprimed under the appropriate culture conditions (Fig. 2A). Repriming downregulated naïve markers and upregulated primed pluripotency markers across all lines (Fig. 2B, C). We then monitored D4Z4 DNA methylation across reprimed passages (RPs). In non-FSHD cells, methylation progressively increased from the hypomethylated naïve state (Fig. S2A, B). In contrast, FSHD2#1 remained markedly hypomethylated after repriming (13.2%), whereas its isogenic control FSHD2#1_IC became partially remethylated (29.2%). FSHD2#2 achieved 33.6% methylation, compared with 51.6% in FSHD2#2_IC (Fig. 2D, E). Thus, FSHD2 cells showed impaired D4Z4 DNA methylation during repriming, which was partially restored by genetic correction of *SMCHD1*.

**Figure 2.**
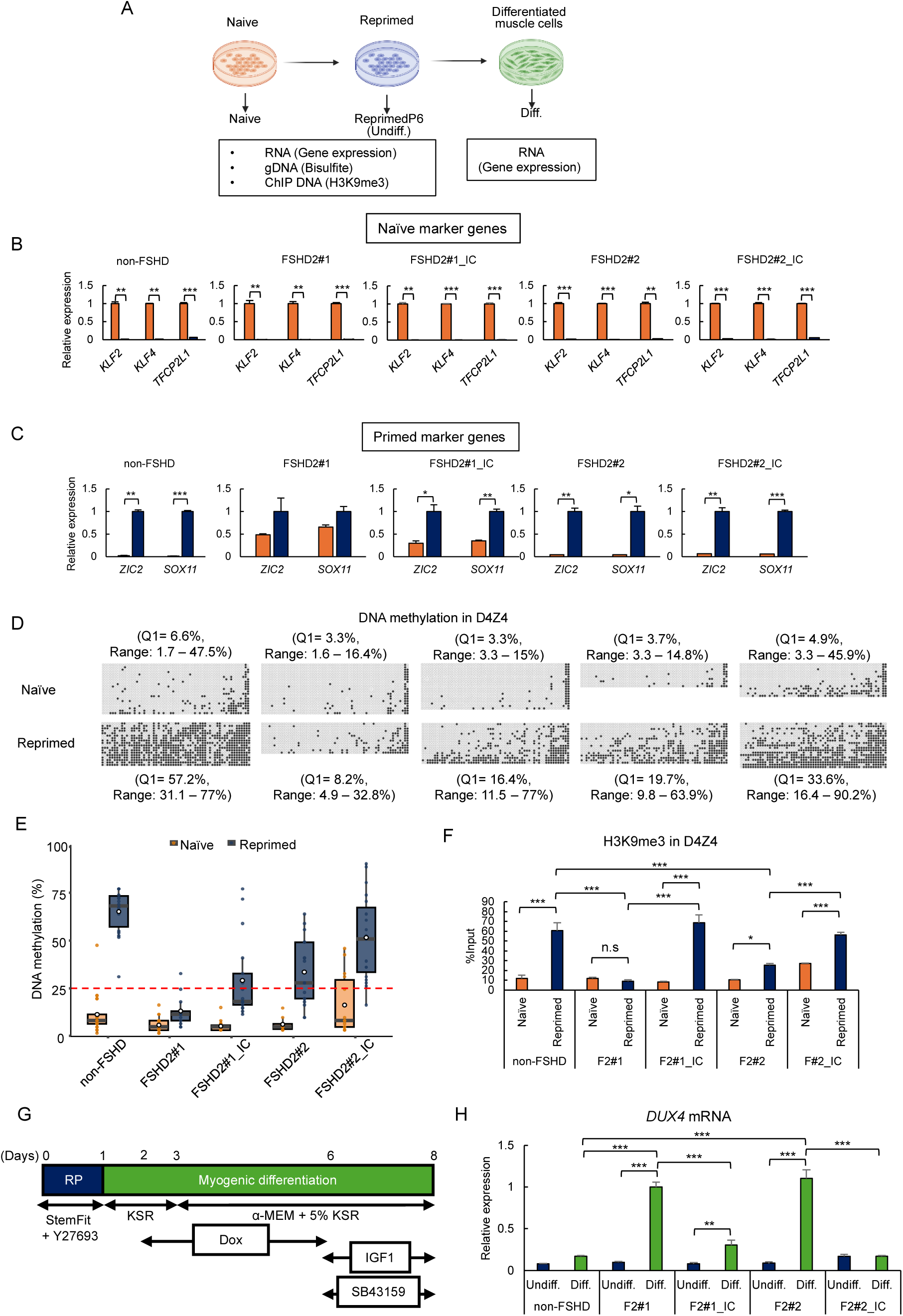
Defective Epigenetic Regulation of D4Z4 During Repriming of FSHD2 Cells Drives Ectopic DUX4 Expression after Differentiation. See also Supplementary Fig. S2. (A) Schematic overview of the conversion of naïve iPSCs to the reprimed state and myogenic differentiation. (B) Relative mRNA expression of naïve pluripotency marker genes KLF2, KLF4, and TFCP2L1 in the indicated cell lines during the naïve-to-reprimed transition, determined by RT-qPCR. (C) Relative mRNA expression of primed pluripotency marker genes ZIC2 and SOX11 in the indicated cell lines during the naïve-to-reprimed transition, determined by RT-qPCR. (D) Bisulfite sequencing analysis of DNA methylation at D4Z4 in naïve and reprimed iPSCs. Filled and open circles indicate methylated and unmethylated CpG sites, respectively. (E) Quantification of D4Z4 DNA methylation in naïve and reprimed iPSCs. Boxes indicate the interquartile range, center lines indicate the median, and whiskers indicate the range. (F) H3K9me3 enrichment at D4Z4 in non-FSHD, FSHD2 #1, FSHD2 #1 isogenic control (FSHD2 #1_IC), FSHD2 #2, and FSHD2 #2 isogenic control (FSHD2 #2_IC) cells in the naïve and reprimed states, determined by ChIP-qPCR. Enrichment is expressed as percentage of input (% input). (G) Schematic overview of myogenic differentiation following repriming. (H) Relative DUX4 mRNA expression before and after myogenic differentiation of the indicated non-FSHD, FSHD2, and isogenic-control iPSC lines, determined by RT-qPCR. Data in (B), (C), (F), and (H) are presented as the mean ± SEM from three biological replicates. Statistical significance in (B) and (C) was assessed using two-tailed Student’s t-tests. Statistical significance in (F) and (H) was assessed using two-way ANOVA followed by Tukey’s multiple-comparisons test. *P < 0.05; **P < 0.01; ***P < 0.001; ns, not significant. Alt text: Multi-panel figure comparing D4Z4 DNA methylation, H3K9me3 enrichment, and *DUX4* expression during repriming and subsequent myogenic differentiation. Schematics, bisulfite sequencing patterns, box plots, and gene expression graphs show impaired establishment of repressive epigenetic marks in FSHD2 cells, followed by increased *DUX4* expression after myogenic differentiation.

We next examined H3K9me3, a repressive histone modification depleted in the D4Z4 region in FSHD[52]. H3K9me3 was low in naïve cells across all backgrounds and accumulated progressively during repriming of non-FSHD cells (Fig. S2C, 2F). Reprimed non-FSHD and isogenic control cells became enriched in H3K9me3 at D4Z4, whereas FSHD2 cells showed little or no re-establishment (Fig. 2F). Despite these differences, *DUX4* was strongly suppressed after repriming in all lines (Fig. S2D). These results show that DNA methylation and H3K9me3 are established in D4Z4 during repriming and that this process is impaired in FSHD2 cells. To determine whether this defect was associated with subsequent disease-relevant transcription, we differentiated reprimed iPSCs into skeletal muscle cells using doxycycline-inducible MYOD[32, 53] (Fig. 2G). All lines showed downregulated pluripotency markers (*NANOG*, *OCT3/4*) and upregulated myogenic ones (*MYH3*, *MYOG*) while forming myotube-like structures (Fig. S2E–G). After differentiation, FSHD2 cells activated *DUX4* and its downstream targets relative to non-FSHD cells (Fig. 2H, Fig. S2H). Thus, defective D4Z4 repression was detectable during repriming before *DUX4* dysregulation, which became apparent after myogenic differentiation.

### Haplotype-resolved D4Z4 DNA Methylation Dynamics During Naïve-to-reprimed Conversion

Given the limited accuracy of D4Z4 methylation detection by PCR-based bisulfite sequencing—owing to multiple homologies across the human genome[16]—we used ultra long-read sequencing for allele-specific, single-molecule-resolution analysis of repeat arrays in a non-FSHD control line. In the naïve state, D4Z4 arrays were hypomethylated across all haplotypes (Fig. 3A–D). During the naïve-to-reprimed transition, methylation increased gradually and reached a plateau by passage 6 (Reprimed P6). Notably, longer alleles became hypermethylated earlier, whereas the shorter ones showed slower induction, suggesting that copy number influenced the kinetics of DNA methylation (Fig. 3E). In this model, the efficiency of methylation was reflected by differences in methylation dynamics at earlier passages. In contrast, and consistent with the results of bisulfite sequencing, FSHD2 cells consistently maintained a hypomethylated state during the repriming process (Fig. 3F). Furthermore, although an increase in methylation was observed in isogenic controls, repeat length remained identical to that of parental cells, indicating that methylation was delayed owing to the repeat length (Fig. 3F, G, Fig. S3A, B).

**Figure 3.**
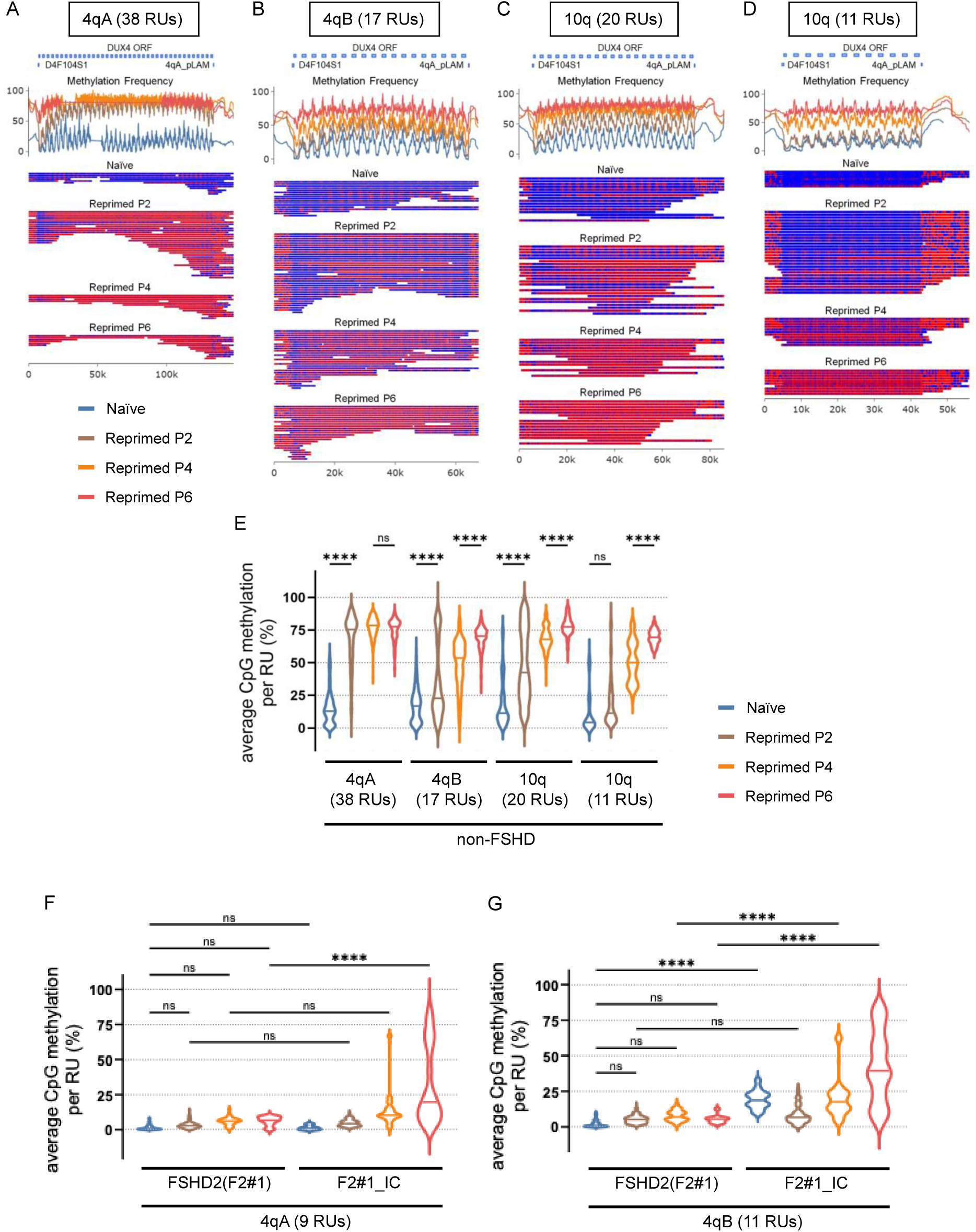
Haplotype-resolved D4Z4 DNA methylation dynamics during naïve-to-reprimed conversion. See also Supplementary Fig. S3. (A–D) Haplotype-resolved methylation frequency plot and individual aligned reads with 5mC modifications (red: methylated; blue unmethylated) during naïve to reprimed states after two, four, and six passages (P2, P4, P6) in non-FSHD iPSCs within A) the 4qA allele with 38 full D4Z4 RUs, B) the 4qB allele with 17 RUs, C) the longer 10q allele with 20 RUs, and D) the shorter 10q allele with 11 RUs. (E) Violin plot of average CpG methylation levels per D4Z4 RU per haplotype in (A–D). (F, G) Violin plot of average CpG methylation levels per D4Z4 RU per 4q haplotype in FSHD2 (F2#1) and its isogenic control (F2#1_IC) iPSCs during naïve to reprimed states after two, four, and six passages (P2, P4, P6) within F) the 4qA allele with 9 full D4Z4 RUs and G) the 4qB allele with 11 RUs. Statistical significance in (E–G) was assessed using two-way ANOVA followed by Tukey’s multiple-comparisons test. ****P < 0.0001; ns, not significant. Alt text: Haplotype-resolved long-read sequencing plots and violin plots showing D4Z4 DNA methylation dynamics during naïve-to-reprimed conversion. Longer D4Z4 arrays acquire methylation earlier than shorter arrays in non-FSHD cells. FSHD2 cells show persistently low methylation, whereas SMCHD1-corrected cells exhibit partial restoration with differences between repeat arrays.

### Reduced Association of Nucleolar Proteins with D4Z4 in FSHD2 During Repriming

To uncover the molecular mechanism underlying the failure of FSHD2 cells to establish repressive epigenomic marks during repriming, we assessed the locus-specific proteome of the D4Z4 region[22, 54]. We used engineered DNA-binding molecule-mediated chromatin immunoprecipitation coupled with mass spectrometry (enChIP-MS), in which a FLAG-tagged catalytically inactive Cas9 (dCas9-FLAG) was targeted to the D4Z4 region via specific single-guide RNAs (sgRNAs) to isolate locus-bound proteins for quantitative proteomic identification (Fig. 4A). We established stable cell lines co-expressing dCas9-FLAG and D4Z4-targeting sgRNAs (Fig. S4A) and validated locus-specific enrichment by ChIP-quantitative PCR (qPCR). dCas9-FLAG enrichment at the D4Z4 region was confirmed only in dCas9-FLAG + sgRNA-expressing cells immunoprecipitated with anti-FLAG antibody, with enrichment detected at regions approximately 1 kb adjacent to the sgRNA target site (Fig. S4B). Using this system, we profiled the D4Z4-associated proteome during repriming in non-FSHD, FSHD2#1, and FSHD2#1_IC lines (Fig. 4B). Bisulfite sequencing confirmed that all lines exhibited the expected DNA methylation dynamics during repriming (Fig. S4C). SMCHD1 binding at the D4Z4 region showed a passage-dependent increase in non-FSHD cells during repriming, whereas SMCHD1 recruitment was reduced by approximately 50% in FSHD2#1 cells (Fig. S4D). To trace the dynamics of D4Z4-bound proteins during repriming in non-FSHD cells, we identified 164 proteins that accumulated at the D4Z4 region (Log2FC(reprimed P3 or P6 / Naïve) > 2) (Table S2). Notably, our analysis identified multiple epigenetic regulators, including DNMT3A, DNMT3B, DNMT1, CBX5 (HP1α), and EHMT1. Several previously reported D4Z4-associated proteins were also recovered, supporting the validity of our locus-specific proteomic approach[22]. The recruitment of these modifiers aligns with the observed establishment of DNA methylation and H3K9me3 in the D4Z4 region during repriming.

**Figure 4.**
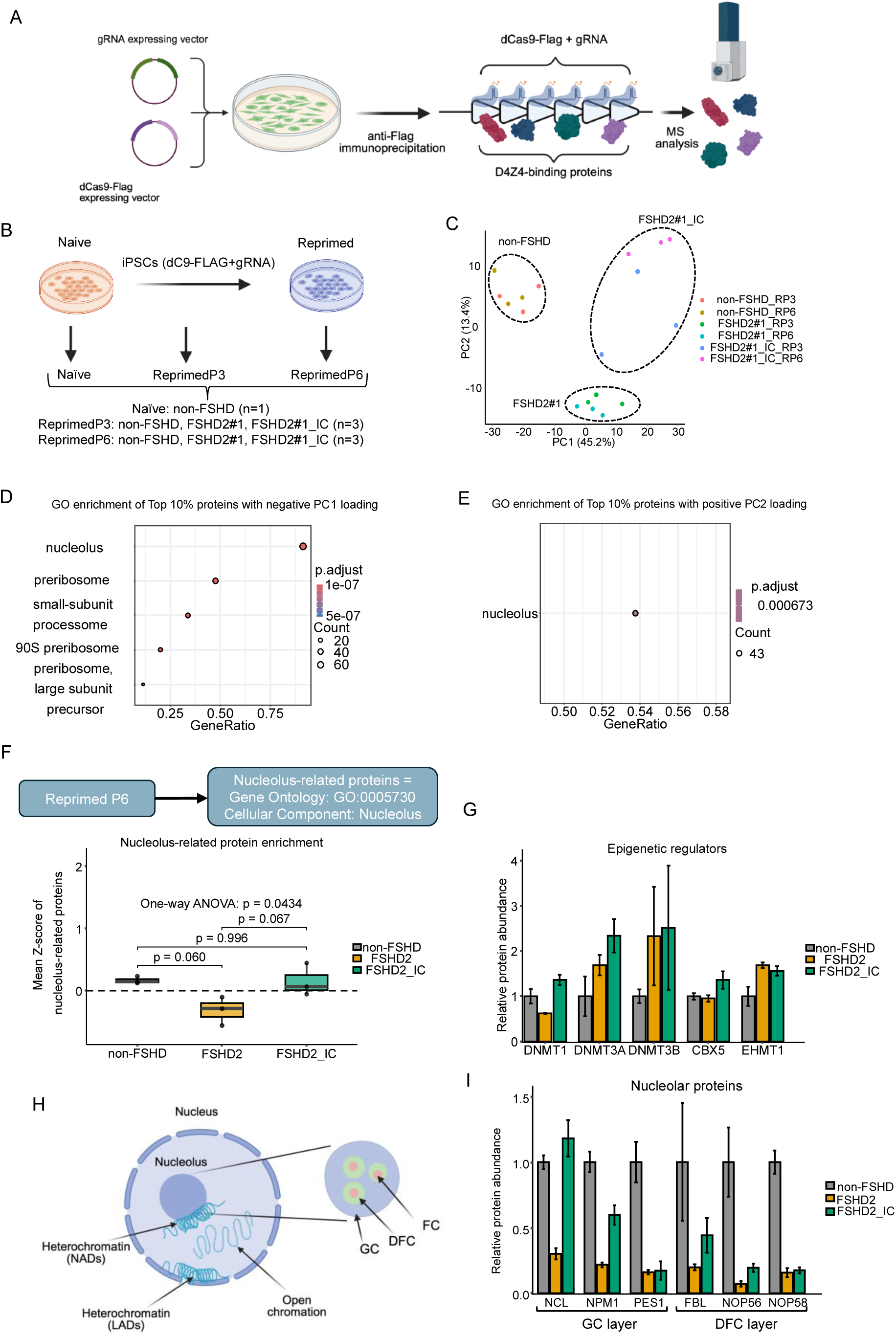
Reduced association of nucleolar proteins with D4Z4 in FSHD2 during repriming See also Supplementary Fig. S4. (A) Schematic overview of engineered DNA-binding molecule-mediated chromatin immunoprecipitation coupled with mass spectrometry (enChIP-MS) for identification of proteins associated with the D4Z4 locus. (B) Experimental design for enChIP-MS analysis during repriming of non-FSHD, FSHD2 #1, and FSHD2 #1 isogenic-control (FSHD2 #1_IC) iPSCs. Samples were collected at Naïve (only Non-FSHD, n=1), reprimed passages 3 (RP3, n=3) and 6 (RP6, n=3). (C) Principal component analysis (PCA) of D4Z4-associated proteomes from non-FSHD, FSHD2 #1, and FSHD2 #1_IC cells at RP3 and RP6. PC1 and PC2 explain 45.2% and 13.4% of the total variance, respectively. Data represent three biological replicates per group. (D) Gene Ontology (GO) Cellular Component enrichment analysis of proteins within the top 10% of negative PC1 loadings. (E) GO Cellular Component enrichment analysis of proteins within the top 10% of positive PC2 loadings. GO terms with adjusted P < 0.05 are shown. (F) Nucleolar protein scores at RP6 calculated from normalized abundances of MS-detected proteins annotated to the GO Cellular Component term “nucleolus” (GO:0005730). Protein abundances were standardized by z-score transformation, and the mean z score across detected nucleolar proteins was calculated for each biological replicate. (G) Relative abundance of representative epigenetic regulators detected in the D4Z4-associated proteome at RP6. (H) Schematic representation of nucleolar architecture and higher-order chromatin organization. The nucleolus consists of the fibrillar center (FC), dense fibrillar component (DFC), and granular component (GC). Heterochromatin-rich genomic regions can associate with the nucleolar and nuclear peripheries as nucleolus-associated domains (NADs) and lamina-associated domains (LADs), respectively. (I) Relative abundance of representative nucleolar proteins associated with the granular component (GC) and dense fibrillar component (DFC) detected at ReprimedP6. Data in (G, I) are presented as mean ± SEM from three biological replicates. Statistical significance in (F) was assessed using one-way ANOVA followed by Tukey’s honestly significant difference (HSD) test. *P < 0.05; ns, not significant. See Materials and Methods for detailed proteomic analyses. Alt text: Multi-panel figure showing D4Z4-associated proteomic changes during repriming. An enChIP-MS workflow, principal component analysis, Gene Ontology enrichment plots, protein abundance graphs, and a nucleolar organization schematic reveal reduced association of nucleolar proteins with D4Z4 in FSHD2 cells, with partial recovery following SMCHD1 correction.

To compare D4Z4-associated proteomes across genetic backgrounds while accounting for differences in repeat copy number and chromatin abundance, MS intensities were normalized to histone abundance (Table S3). Principal component analysis (PCA) revealed distinct cell-line-dependent proteomic profiles, with PC1 accounting for 45.2% and PC2 for 13.4% of total variance (Fig. 4C). Gene Ontology (GO) analysis showed enrichment of nucleolus-related terms in these components (Fig. 4D, E, Fig. S4E). To further evaluate nucleolus-related protein association with D4Z4, we extracted all detected nucleolus-related proteins from our dataset at RP6 and calculated a composite “nucleolar protein score” for each cell line. Protein intensities were standardized by Z-score transformation for each protein across samples, and the resulting values were averaged for each biological replicate to obtain a nucleolar protein score. FSHD2#1 cells showed a lower nucleolar protein score than non-FSHD and isogenic control cells (Fig. 4F). Repressive epigenetic modifiers—including DNA methyltransferases and H3K9me3-related heterochromatin factors—were associated with the D4Z4 region in FSHD2#1 cells at levels comparable to or higher than those observed in non-FSHD cells (Fig. 4G). Thus, FSHD2#1 cells showed reduced association of nucleolar proteins with D4Z4 despite the detection of canonical epigenetic regulators. The nucleolus comprises three distinct sub-compartments, with the outermost granular component layer anchoring genomic DNA to form heterochromatin-rich NADs (Fig. 4H)[55, 56]. Comparing the D4Z4-binding levels of representative proteins residing in the granular and dense fibrillar nucleolar sub-compartments revealed that their association was decreased in FSHD2#1 cells, whereas their binding was partially rescued in isogenic controls (Fig. 4I). These results suggest that the impaired establishment of a repressive epigenome in FSHD2 cells is accompanied by reduced interaction with nucleolar proteins, possibly owing to altered association between the D4Z4 region and the nucleolar microenvironment.

### Altered Subnuclear Localization of D4Z4 in FSHD2

We next examined whether the altered nucleolar protein association detected by enChIP-MS was accompanied by changes in D4Z4 subnuclear localization. D4Z4 was visualized by CRISPR-mediated imaging[44] specific to 4q D4Z4 and the adjacent p13E11 region (Fig. 5A). NPM1 was simultaneously immunostained to visualize the nucleolus. The spatial localization of D4Z4 foci was categorized into three distinct nuclear compartments: nucleolar-associated (Nucleoli), nuclear lamina-associated (Lamina), and nucleoplasm (Nucleoplasm). The first two are heterochromatin-rich repressive domains, whereas the nucleoplasm is associated with open, transcriptionally active chromatin (Fig. 5B). In reprimed non-FSHD and isogenic control cells, approximately 50% of D4Z4 loci localized near the nucleolus and approximately 20% near the nuclear lamina. FSHD2 cells showed reduced association with both compartments and a corresponding increase in nucleoplasmic localization (Fig. 5C, D). Notably, approximately 50% of D4Z4 loci were already nucleolus-proximal in naïve non-FSHD cells, despite their hypomethylated state, with a spatial distribution akin to that of reprimed cells (Fig. 5E). Furthermore, re-analysis of published Nucleolus-associated domain-seq (NAD-seq) datasets from naïve and primed hESCs[45] showed a higher proportion of NAD-positive 10-kb bins in D4Z4-containing regions than in a low-NAD control region, albeit lower than the canonical rDNA NAD-positive reference (Fig. 5F, Fig S5). These findings demonstrate that the D4Z4 region is near the nucleolus prior to acquiring repressive epigenetic marks and that this positioning is disrupted in FSHD2 cells (Fig. 5G).

**Figure 5.**
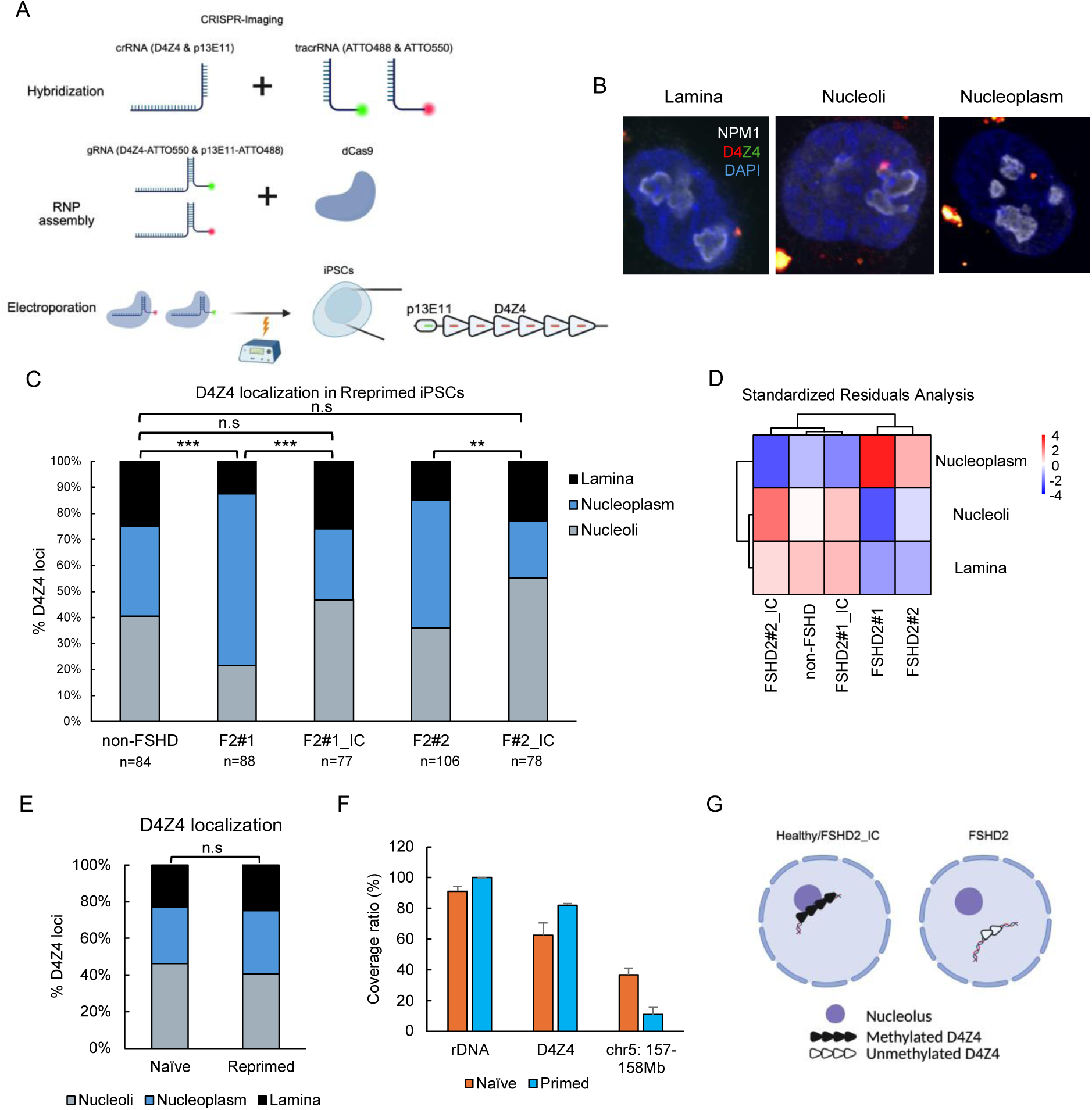
Altered subnuclear localization of the D4Z4 region in FSHD2. See also Supplementary Fig. S5. (A) Schematic overview of the CRISPR-based imaging strategy used to visualize D4Z4. crRNAs targeting the D4Z4 and p13E11 regions were hybridized with fluorophore-labeled tracrRNAs and complexed with dCas9 to form RNP complexes, which were introduced into cells by electroporation. (B) Representative images of D4Z4 localization relative to the nuclear periphery and nucleolus. Nucleoli were visualized by NPM1 immunostaining. D4Z4 signals were classified as nuclear-periphery-proximal (Lamina), nucleolus-proximal (Nucleoli), or nucleoplasmic (Nucleoplasm). Scale bar, 5 μm. (C) Distribution of D4Z4 signals among Lamina, Nucleoli, and Nucleoplasm categories in the indicated reprimed iPSC lines. Data were obtained from four independent biological experiments; total analyzed signal/cell values are indicated in the figure. Overall differences in localization distributions were assessed using chi-square tests, followed by pairwise chi-square comparisons with Benjamini–Hochberg correction for multiple testing. (D) Adjusted residual analysis of the D4Z4 localization distributions shown in (C). Absolute adjusted residual values >1.96 were considered significant. (E) Comparison of D4Z4 subnuclear localization between naïve and reprimed non-FSHD iPSCs. Data were obtained from four independent biological experiments. Statistical significance was assessed using a chi-square test. (F) Re-analysis of publicly available NAD-seq datasets from naïve and primed human embryonic stem cells. NAD-positive coverage was compared between rDNA, D4Z4, and a low-NAD reference region on chromosome 5 (chr5:157–158 Mb). rDNA was included as a known NAD-associated region, whereas the chromosome 5 interval was selected as a genomic region showing low NAD-seq coverage. See Materials and Methods for details. (G) Schematic model summarizing the observed subnuclear distribution of D4Z4 in non-FSHD and FSHD2 cells. *P < 0.05; **P < 0.01, ***P < 0.001; ns, not significant. Alt text: Multi-panel figure examining D4Z4 subnuclear localization using CRISPR-based fluorescence imaging. Microscopy images, localization distribution plots, adjusted residual analyses, and NAD-seq comparisons show frequent D4Z4 proximity to nucleoli in non-FSHD cells, including the naïve state, whereas FSHD2 cells exhibit reduced nucleolar association and increased nucleoplasmic localization.

### NPM1 Depletion Delays D4Z4 DNA Methylation and Enhances *DUX4* Dysregulation in Susceptible FSHD Backgrounds

NPM1 is a major component of the nucleolar granular compartment, and its depletion can disrupt NADs and their repressive chromatin[57]. To test whether perturbing the nucleolar environment affected D4Z4 localization and repression, we depleted NPM1 during repriming of non-FSHD cells (Fig. 6A). NPM1 depletion was confirmed at both RNA and protein levels (Fig. S6A–C). Depletion of NPM1 did not alter naïve and primed pluripotency marker gene expression, indicating that siNPM1 did not interfere with the overall progression of repriming (Fig. S6D, E). CRISPR-imaging confirmed that siNPM1 resulted in displacement of the D4Z4 region from the nucleolus to the nucleoplasm (Fig. 6B). At RP3, 37.1% of D4Z4 DNA was methylated in control cells, with corresponding values of 11.3% and 13.9% with two independent *NPM1* siRNAs. By RP6, however, methylation returned to near control levels (Fig. 6C). H3K9me3 showed a more modest transient reduction at RP3 and recovered entirely by RP6 (Fig. S6F). Consistent with the eventual D4Z4 DNA methylation, NPM1 depletion during repriming did not induce aberrant *DUX4* expression after myogenic differentiation of non-FSHD cells (Fig. 6D). Thus, NPM1 depletion altered D4Z4 positioning and delayed, but did not prevent, DNA methylation.

**Figure 6.**
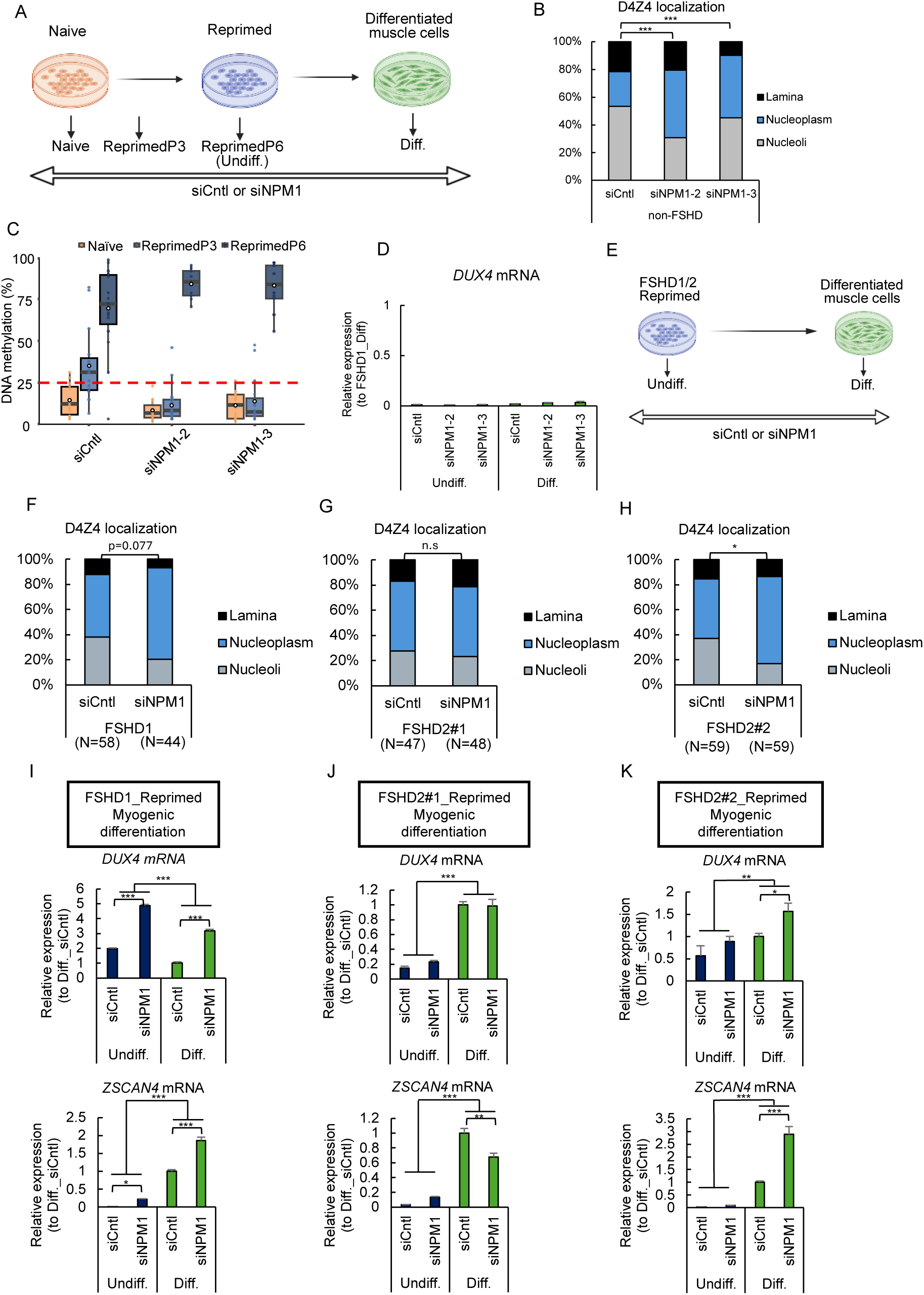
NPM1 depletion delays the establishment of D4Z4 DNA methylation during repriming. See also Supplementary Fig. S6-8. (A) Schematic overview of NPM1 depletion during repriming and subsequent myogenic differentiation of non-FSHD iPSCs. (B) D4Z4 subnuclear localization following siCtrl or siNPM1 treatment, determined by CRISPR imaging. Nucleolin (NCL) was used as the nucleolar marker. D4Z4 localization was classified as described in Fig. 4. Overall differences in localization distributions were assessed using chi-square tests, followed by pairwise chi-square comparisons with Benjamini–Hochberg correction for multiple testing. (C) D4Z4 DNA methylation in naïve, RP3, and RP6 cells following siCtrl or siNPM1 treatment, determined by bisulfite sequencing. Each point represents an individual bacterial clone-derived bisulfite sequence obtained from a single genomic DNA sample. Boxes indicate the interquartile range, center lines indicate the median, and whiskers indicate the range. (D) Relative DUX4 mRNA expression before and after myogenic differentiation of cells subjected to siCtrl or siNPM1 treatment during repriming, determined by RT-qPCR. (E) Schematic overview of NPM1 depletion during repriming and subsequent myogenic differentiation of FSHD1 and FSHD2 iPSCs. (F–H) Distribution of D4Z4 signals among Lamina, Nucleolus, and Nucleoplasm categories in FSHD1, FSHD2#1, and FSHD2#2 cells following siCtrl or siNPM1 treatment. (I–K) Relative mRNA expression of DUX4 and ZSCAN4 in FSHD1, FSHD2#1, and FSHD2#2 iPSCs before and after myogenic differentiation of cells treated with siCtrl or siNPM1 during repriming. Quantitative data are presented as the mean ± SEM where applicable. For imaging analyses in (B, F, G, H), statistical significance was assessed using chi-square tests. Gene-expression data in (I–K) are presented as the mean ± SEM from three biological replicates and were analyzed using two-way ANOVA followed by Tukey’s multiple-comparisons test. *P < 0.05; **P < 0.01; ***P < 0.001; ns, not significant. Alt text: Multi-panel figure examining the effects of NPM1 depletion on D4Z4 localization, DNA methylation, and *DUX4* expression. Experimental schematics, localization plots, methylation box plots, and gene expression graphs show reduced nucleolar proximity and delayed methylation in non-FSHD cells, with enhanced *DUX4* expression after myogenic differentiation in selected FSHD backgrounds.

We next examined the consequences of NPM1 depletion in FSHD backgrounds. To test this, we knocked down *NPM1* in reprimed FSHD1 and FSHD2 iPSC lines. First, FSHD1 patient-derived iPSCs carrying a contracted array of 3 RUs on the pathogenic 4qA allele[33] (Table S1) were converted to naïve iPSCs and subsequently reprimed, with the expected marker gene expression confirmed during primed-to-naïve conversion and repriming (Fig. S7A, B). Bisulfite sequencing was conducted using two distinct assays: one targeting the 5’ *DUX4* region (which measures both long and short arrays) and another specifically targeting the distal 4qA allele (to read out the pathogenic short array)[50]. The 4qA-specific assay revealed persistent hypomethylation across all pluripotency states, whereas the 5’ *DUX4* region was hypomethylated in naïve cells but re-established DNA methylation during repriming, as in non-FSHD cells (Fig. S7C). NPM1 was then depleted during repriming of FSHD1, FSHD2#1, and FSHD2#2 cells before myogenic differentiation (Fig. 6E). NPM1 depletion did not cause further detectable reductions in D4Z4 DNA methylation or H3K9me3 enrichment in FSHD cells (Fig. S8A, B). In FSHD1 cells, NPM1 depletion reduced the nucleolus-proximal fraction and increased nucleoplasmic D4Z4 localization, although the overall change was not statistically significant (P = 0.077) (Fig. 6F). After myogenic differentiation, *DUX4* and *ZSCAN4* expression increased (Fig. 6I, Fig. S8C). FSHD2#1 cells, which already showed predominantly nucleoplasmic D4Z4 localization, exhibited no detectable additional spatial change or increase in *DUX4* or *ZSCAN4* expression (Fig. 6G, J, Fig. S8D). In contrast, NPM1 depletion caused a significant shift of D4Z4 toward the nucleoplasm in FSHD2#2 cells and was accompanied by increased *DUX4* and *ZSCAN4* expression after differentiation (Fig. 6H, K, Fig. S8E). Thus, the consequences of NPM1 depletion differed among FSHD backgrounds, with further spatial alterations accompanied by enhanced disease-associated transcription in FSHD1 and FSHD2#2 but not FSHD2#1.

### SMCHD1-dependent and -independent *De Novo* DNA Methylation Dynamics in Various Macrosatellite Arrays

Association of D4Z4 with the nucleolar environment prompted us to examine whether other large tandem repeat arrays underwent similar DNA methylation dynamics during the naïve-to-reprimed transition. We first analyzed the rDNA array, a well-characterized NAD located on acrocentric chromosomes[58, 59]. The rDNA array showed distinct regional methylation dynamics, with the intergenic region remaining relatively hypomethylated, whereas DNA methylation increased within the coding region during repriming (Fig. 7A, Fig. S9A). We next examined SST1, another macrosatellite repeat family[60], which also showed dynamic DNA methylation changes during repriming (Fig. 7B, Fig. S9B).

**Figure 7.**
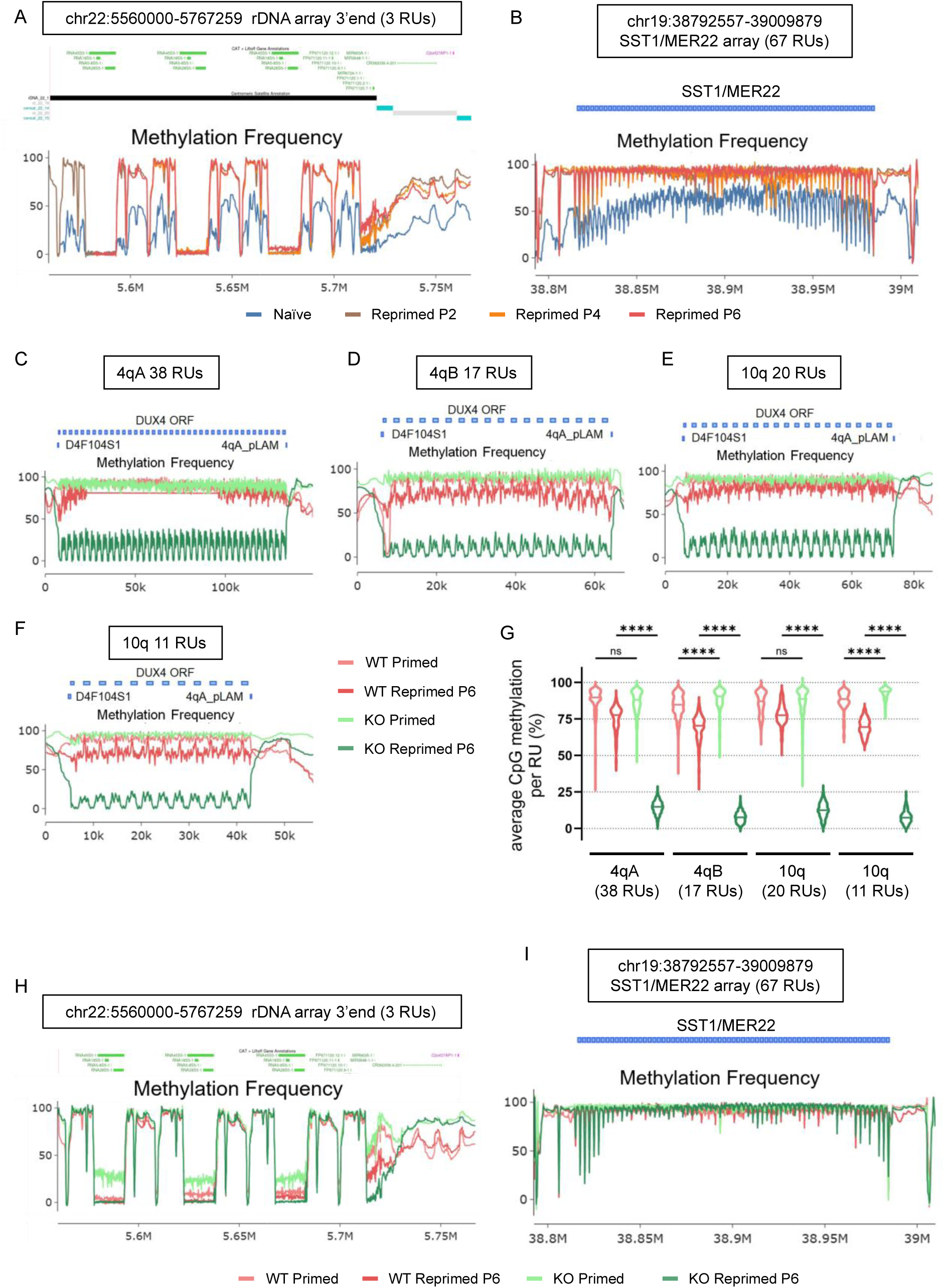
SMCHD1-dependent and -independent de novo DNA methylation dynamics in various macrosatellite arrays. See also Supplementary Fig. S9. (A, B) Methylation frequency plot during naïve to reprimed states in non-FSHD iPSCs A) at the 3’ end of chr22 rDNA array with UCSC genome browser annotations of genes and centromeric satellites and B) chr19 SST1/MER22 array on CHM13-T2T. (C–F) Haplotype-resolved methylation frequency plot of primed and reprimed states after six passages in non-FSHD (WT) iPSCs and SMCHD1 knockout (KO) iPSCs. (G) Violin plot of average CpG methylation levels per D4Z4 RU per haplotype in (C–F). (H, I) Methylation frequency plot of primed and reprimed states after six passages in WT and KO iPSCs H) at the 3’ end of chr22 rDNA array and I) chr19 SST1/MER22 array on CHM13-T2T. Statistical significance in (H) was assessed using two-way ANOVA followed by Tukey’s multiple-comparisons test. ****P < 0.0001; ns, not significant. Alt text: Long-read DNA methylation profiles and violin plots comparing D4Z4, rDNA, and SST1 macrosatellite arrays during repriming. Haplotype-resolved analyses show markedly impaired D4Z4 methylation establishment following SMCHD1 knockout, whereas methylation changes at rDNA and SST1 arrays are comparatively preserved.

To determine whether SMCHD1 contributed to DNA methylation establishment at these large tandem repeat arrays, we generated *SMCHD1*-knockout (KO) iPSCs from the non-FSHD line (Fig. S9C–G). Loss of SMCHD1 markedly impaired DNA methylation across D4Z4 arrays during repriming (Fig. 7C–G, Fig. S9H–K). In contrast, methylation dynamics at the rDNA and SST1 arrays were comparatively preserved in *SMCHD1*-KO cells (Fig. 7H, I, Fig. S9L, M). These findings indicate that developmental DNA methylation is established differently across large tandem repeat families, with D4Z4 showing a particularly strong dependence on SMCHD1.

## DISCUSSION

The developmental timing and mechanisms by which the repressive epigenome is established in the D4Z4 region have remained largely unknown. Although DNA hypomethylation, lack of heterochromatin marks, and aberrant *DUX4* expression are well-established molecular hallmarks of FSHD, previous experimental systems have predominantly examined cellular states in which the D4Z4 epigenetic landscape had already been formed[22, 61]. Here, we established a human naïve-to-reprimed iPSC system that allowed us to follow D4Z4 repression across a developmental transition representative of the peri-implantation period. In non-FSHD cells, DNA methylation in the D4Z4 region transitioned from a hypomethylated to a repressed state during repriming, whereas this process was impaired in FSHD cells. Importantly, these abnormalities preceded skeletal muscle differentiation and *DUX4* activation. Thus, our experimental model provides access to the developmental process leading to the FSHD-associated epigenetic state.

Haplotype-resolved long-read analysis revealed distinct DNA methylation kinetics among individual D4Z4 arrays within the same cellular environment. This indicates that methylation establishment is influenced by not only the availability of *trans*-acting epigenetic machinery, but also the genomic properties of individual arrays. Repeat length likely represents a major *cis*-factor, given the observed length dependency among arrays with different copy numbers and hypomethylation of shorter D4Z4 regions in FSHD. Nevertheless, because the arrays also differ in chromosomal and haplotypic context, our data do not establish repeat length as the sole determinant.

*SMCHD1* knockout distinguished this array-dependent variation from a *trans*-acting requirement for D4Z4 methylation. Complete SMCHD1 loss markedly impaired methylation across D4Z4 arrays, including the long 4qA array that was efficiently methylated in parental cells. Thus, array-dependent variation occurs within a broader requirement for SMCHD1 function. By contrast, methylation dynamics at the rDNA array and SST1 were comparatively preserved after SMCHD1 loss, arguing against a general failure of repetitive-DNA methylation during repriming. Hence, distinct tandem-repeat families employ different mechanisms for developmental epigenome establishment, with D4Z4 showing a particularly strong dependence on SMCHD1.

This framework helps interpret the graded methylation defects observed across FSHD2 backgrounds. FSHD2#1, carrying a 9-RU 4qA allele and a heterozygous nonsense *SMCHD1* mutation, showed a more pronounced defect than FSHD2#2, which carries a 12-RU array and an in-frame *SMCHD1* mutation. Because these lines differ in both repeat architecture and *SMCHD1* genotype, their individual contributions cannot be resolved by this comparison. However, our long-read and knockout analyses independently demonstrated array-dependent methylation kinetics and SMCHD1 requirement. Consistent with these findings, *SMCHD1* correction in isogenic controls increased D4Z4 methylation but did not fully restore it to non-FSHD levels. Given that D4Z4 methylation is influenced by repeat-array length[21], this gradient methylation recovery suggests that SMCHD1 and repeat architecture may jointly shape the efficiency of DNA methylation in the D4Z4 region. Notably, defects in the two FSHD2 lines were concordant with the clinical severities of the corresponding patients, consistent with the correlation between D4Z4 methylation and disease severity[62]. Even though this observation is limited to two patient backgrounds, the concordance between methylation establishment and clinical phenotype raises the possibility that the naïve-to-reprimed model captures patient-specific differences in developmental epigenetic regulation, which may be relevant to phenotypic severity. More broadly, this platform may provide a framework for investigating how genetic and extrinsic factors influence the establishment of D4Z4 repression during developmental epigenetic remodeling.

Interestingly, H3K9me3 and DNA methylation showed distinct responses to *SMCHD1* correction in FSHD2 cells, indicating that these two components of the D4Z4 repressive epigenome were not regulated in the same way during development. In isogenic controls, DNA methylation remained only partial, whereas H3K9me3 was restored to levels comparable to those of non-FSHD cells. This differential response aligns with reports linking SMCHD1 to H3K9me3-associated heterochromatin. During X-chromosome inactivation, SMCHD1 contributes to heterochromatin formation, along with H3K9me3-enriched domains[63]. In human myoblasts, SMCHD1 ablation reduces H3K9me3 at D4Z4 and across many SMCHD1-associated heterochromatic domains, whereas D4Z4 DNA methylation remains largely unaffected[23]. Thus, the differential recovery of H3K9me3 and DNA methylation after *SMCHD1* correction supports a model in which these two repressive chromatin features are related but not obligatorily coupled during D4Z4 epigenome establishment.

Nuclear organization represents an additional regulatory layer. Locus-specific proteomics revealed reduced association of nucleolar proteins with D4Z4 in FSHD2#1 cells despite continued detection of several canonical chromatin regulators. Importantly, correction of the *SMCHD1* mutation (FSHD2#1_IC) partially restored nucleolus-related protein signals, suggesting that SMCHD1 function contributes to the molecular environment associated with D4Z4. Consistent with these proteomic findings, spatial imaging further showed frequent nucleolar localization of D4Z4 in non-FSHD and genetically corrected cells, whereas FSHD2 cells exhibited increased nucleoplasmic localization. Consistent with previous reports of nucleolin association with D4Z4[22, 26], our proteomic and imaging analyses revealed D4Z4 localization near the nucleolus and nuclear lamina, which was disrupted in FSHD2 cells. Notably, restoration of nucleolus-related protein signals and nucleolar proximity after *SMCHD1* correction was not accompanied by complete recovery of D4Z4 DNA methylation, particularly in FSHD2#1_IC cells. This discrepancy suggests that nucleolar proximity and DNA methylation establishment are not obligatorily coupled. Instead, nuclear organization may provide a permissive environment that facilitates the establishment of repressive chromatin, whereas additional factors determine the efficiency and extent of DNA methylation acquisition. One potential contributor is the cis-acting D4Z4 repeat architecture, as our haplotype-resolved analysis revealed differences in methylation acquisition kinetics among repeat arrays. However, because repeat length, haplotype context, and other genetic factors cannot be fully separated in the present comparisons, their individual contributions remain unresolved. Furthermore, nucleolar association was already evident in the naïve state, preceding substantial DNA methylation during repriming. This temporal gap suggests that nucleolar localization is not simply a consequence of the established repressive epigenome but represents a pre-existing feature of D4Z4 nuclear organization. This organization is consistent with studies in mouse ESCs and human 8-cell-like cells linking LINE1 RNA and nucleolar organization to the repression of *Dux/DUX*-associated developmental transcriptional programs[45, 64]. Along with previous evidence of a link between the nucleolus and heterochromatin organization, these observations raise the possibility that the nucleolar environment contributes to establishment as well as maintenance of D4Z4 repression.

NPM1 depletion further supported this relationship while defining its limits. NPM1 depletion reduced D4Z4 nucleolar proximity and delayed DNA methylation in non-FSHD cells, but methylation was subsequently restored without aberrant *DUX4* activation after myogenic differentiation. This is consistent with recent evidence that NPM1-mediated nucleolar association facilitates the establishment of repressive chromatin at NADs, whereas disruption of this association per se is insufficient to induce their transcriptional activation[57]. Thus, perturbing the nucleolar environment delays rather than prevents repression, consistent with a role in defining its timing or efficiency rather than functioning as an essential requirement for DNA methylation. This differs from the strong impairment after complete SMCHD1 loss, although partial NPM1 depletion and complete *SMCHD1* knockout cannot be directly compared. Together, these phenotypes suggest distinguishable contributions of nuclear organization and SMCHD1 to D4Z4 repression. The effect of NPM1 depletion also varied across FSHD backgrounds. FSHD2#1 cells, which already showed predominantly nucleoplasmic D4Z4 localization, exhibited little additional spatial or transcriptional response. In contrast, FSHD2#2 cells showed a further nucleoplasmic shift accompanied by increased *DUX4* and *ZSCAN4* expression after myogenic differentiation. FSHD1 cells showed similarly increased *DUX4* and *ZSCAN4* expression, although the spatial change was not statistically significant. These differences suggest that the consequences of perturbing the nucleolar environment depend on the pre-existing genetic and epigenetic context. Alternatively, given the multifunctional nature of NPM1, its effects on *DUX4* regulation may involve mechanisms beyond D4Z4 localization.

Our model clearly showed that defective D4Z4 repression was temporally separated from pathological *DUX4* transcription. *DUX4* remained repressed in reprimed iPSCs regardless of genetic background or D4Z4 epigenetic status. Physiological *DUX4* expression is restricted to very early cleavage-stage embryos[6, 7], and its subsequent ectopic expression is poorly tolerated[65]. Thus, in a primed/reprimed pluripotent state, additional transcriptional mechanisms seem to underlie *DUX4* suppression independently of the local D4Z4 epigenetic state. These findings argue against a simple model in which DNA methylation or H3K9me3 acts as an immediate binary switch for *DUX4* transcription. Instead, we propose a model whereby establishment of a repressive D4Z4 state early in development functions as a long-term epigenetic safeguard, reducing susceptibility of the locus to inappropriate activation during myogenic differentiation. Failure to establish this safeguard may create a latent disease-associated state that remains transcriptionally silent in pluripotent cells but manifests under myogenic conditions. Importantly, the severity of the developmental epigenetic phenotype did not accurately predict the level of *DUX4* expression after myogenic differentiation, where, in addition to defects in the repressive chromatin state, lineage-specific transcriptional and chromatin environments seemed to control *DUX4* levels. The FSHD2#1_IC clone retained comparatively low DNA methylation yet showed markedly reduced *DUX4* activation relative to its parental FSHD2#1 line. These results suggest how multiple repressive layers, including H3K9me3, contribute to the safeguard mechanism. Our data therefore favor a probabilistic, multilayered model, rather than a linear relationship between any single epigenetic mark and *DUX4* output, although DNA methylation levels on the 4qA distal D4Z4 unit show a rough inverse correlation with clinical outcome[51, 66].

Some limitations should be considered. First, the limited number of patient-derived backgrounds prevents resolution of the individual contributions of repeat architecture, *SMCHD1* genotype, and other genetic modifiers. Although long-read analysis distinguished individual D4Z4 arrays, their different methylation kinetics cannot be attributed exclusively to repeat length because chromosomal and haplotypic contexts also differed. Second, ChIP, enChIP, and CRISPR imaging do not fully distinguish individual D4Z4 arrays, limiting direct integration of array-specific methylation with protein association and nuclear positioning. Third, because NPM1 exerts functions beyond nucleolar genome organization, the delay in methylation after its depletion cannot be attributed specifically to altered D4Z4 localization. Direct manipulation of D4Z4 localization will be required to establish spatial causality.

In summary, our human pluripotent stem cell model reveals that FSHD-associated epigenetic abnormalities can emerge during developmental establishment of D4Z4 repression, prior to myogenic *DUX4* activation. Haplotype-resolved analysis identified array-dependent methylation kinetics; *SMCHD1* disruption revealed a strong requirement for efficient methylation establishment across D4Z4 arrays; and proteomic, spatial, and perturbation analyses implicated the nucleolar environment in the timing and efficiency of repression. Together, these findings support distinct contributions of *cis* repeat context, *trans*-acting chromatin regulation, and nuclear organization to D4Z4 repression, providing a framework for understanding how a disease-associated epigenetic state can arise during human developmental transitions.

## ACKNOWLEDGEMENTS

We thank Dr. Satomi Mitsuhashi and Ms. Eri Nonoyama (St. Marianna University School of Medicine) for their assistance with long-read sequencing and data analysis; Ms. Aki Matsumoto (CiRA, Kyoto University) for her assistance with feeder cell preparation; Ms. Belinda Yunita Kaswandy (CiRA, Kyoto University) for her technical guidance and valuable advice on the establishment of naïve iPSCs; Ms. Megumi Narita for performing mass spectrometry sample preparation and analysis; and Dr. Akitsu Hotta (CiRA, Kyoto University) for providing the sgRNA expression vector. We also thank Shoko Tarumoto, Ami Kamano, and the other members of the Single-cell Genome Information Analysis Core (SignAC) at the Institute for the Advanced Study of Human Biology (WPI-ASHBi), Kyoto University, for their technical support. We are grateful to Dr. Tomoya Uchimura (CiRA, Kyoto University) for his valuable advice and technical support. T.K. is particularly grateful to Dr. Ami Kaneko for her continuous support and invaluable advice throughout this study. The graphical abstract was Created in BioRender. Kishimoto, T. (2027) https://BioRender.com/oyhvsr0. ChatGPT (https://chatgpt.com) was used to assist with R code writing and to refine the wording of the manuscript. All AI-generated suggestions were reviewed and verified by the authors. We would like to thank Editage (www.editage.com) for English language editing.

## AUTHOR CONTRIBUTIONS

T.K., M.SH., and H.S. conceived the study and designed the experiments. T.K. performed all experiments unless otherwise indicated and conducted most data analyses. T.T., T.Y., and M.SH. performed long-read sequencing and analysis. M.I. performed MS and proteomic analysis. Y.T. contributed to the conceptual development of the naïve pluripotency model. T.K., M.SH., and H.S. prepared the figures. T.K., M.SH., and H.S. interpreted the data and wrote the manuscript. H.S. supervised the study. All authors reviewed and approved the final manuscript.

## SUPPLEMENTARY DATA

Supplementary Data are available at NAR online.

## DATA AVAILABILITY

MS proteomics data generated in this study have been deposited in the ProteomeXchange Consortium via the jPOST partner repository[67] (https://repository.jpostdb.org/) under the dataset identifier PXD083410 (JPST004884).

Long-read DNA sequencing data for non-FSHD cells were deposited in the Sequence Read Archive (SRA) under BioProject PRJNA1537255. Long-read DNA sequencing data for FSHD patient-derived cells will be available upon request, subject to bioethical approval.

Custom scripts and files used in this study are available in the GitHub repository at https://github.com/mits2112/D4Z4RUmeth/tree/main

