## Supplementary Figures for "Naïve-to-primed human pluripotent conversion captures the dynamics of large tandem array repression in development and disease"

### Supplementary Figure 1
### Establishment of Naïve iPSCs Harboring a Hypomethylated D4Z4 Region

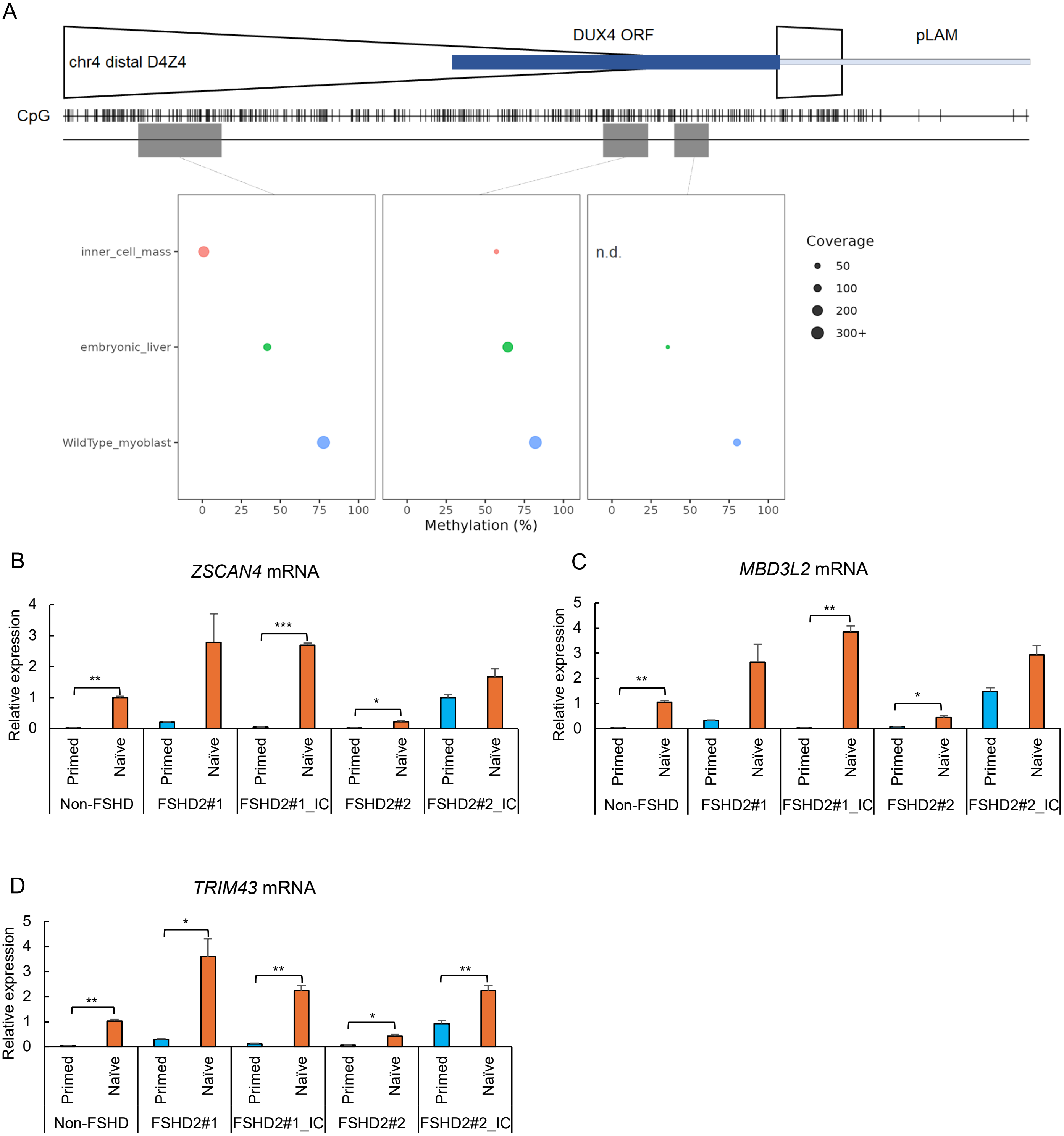



**Supplementary Figure 1. Establishment of Naïve iPSCs Harboring a Hypomethylated D4Z4 Region**

(A) DNA methylation profiles across the distal D4Z4 region obtained by re-analysis of publicly available reduced representation bisulfite sequencing (RRBS) data from human gametes and embryos (Guo et al., 2014). DNA methylation levels are shown as the percentage of methylated CpGs within the indicated D4Z4 regions. (B–D) Relative mRNA expression of the DUX4 target genes ZSCAN4 (B), MBD3L2 (C), and TRIM43 (D) in primed and naïve non-FSHD, FSHD2 #1, FSHD2 #1 isogenic control (FSHD2 #1_IC), FSHD2 #2, and FSHD2 #2 isogenic control (FSHD2 #2_IC) iPSCs, determined by RT-qPCR. Data are presented as mean ± SEM from three biological replicates. Statistical significance was assessed using two-tailed Student’s t tests. $*P < 0.05$; $**P < 0.01$; $***P < 0.001$; ns, not significant.

### Supplementary Figure 2

#### Epigenetic and transcriptional dynamics during D4Z4 repression establishment and subsequent myogenic differentiation

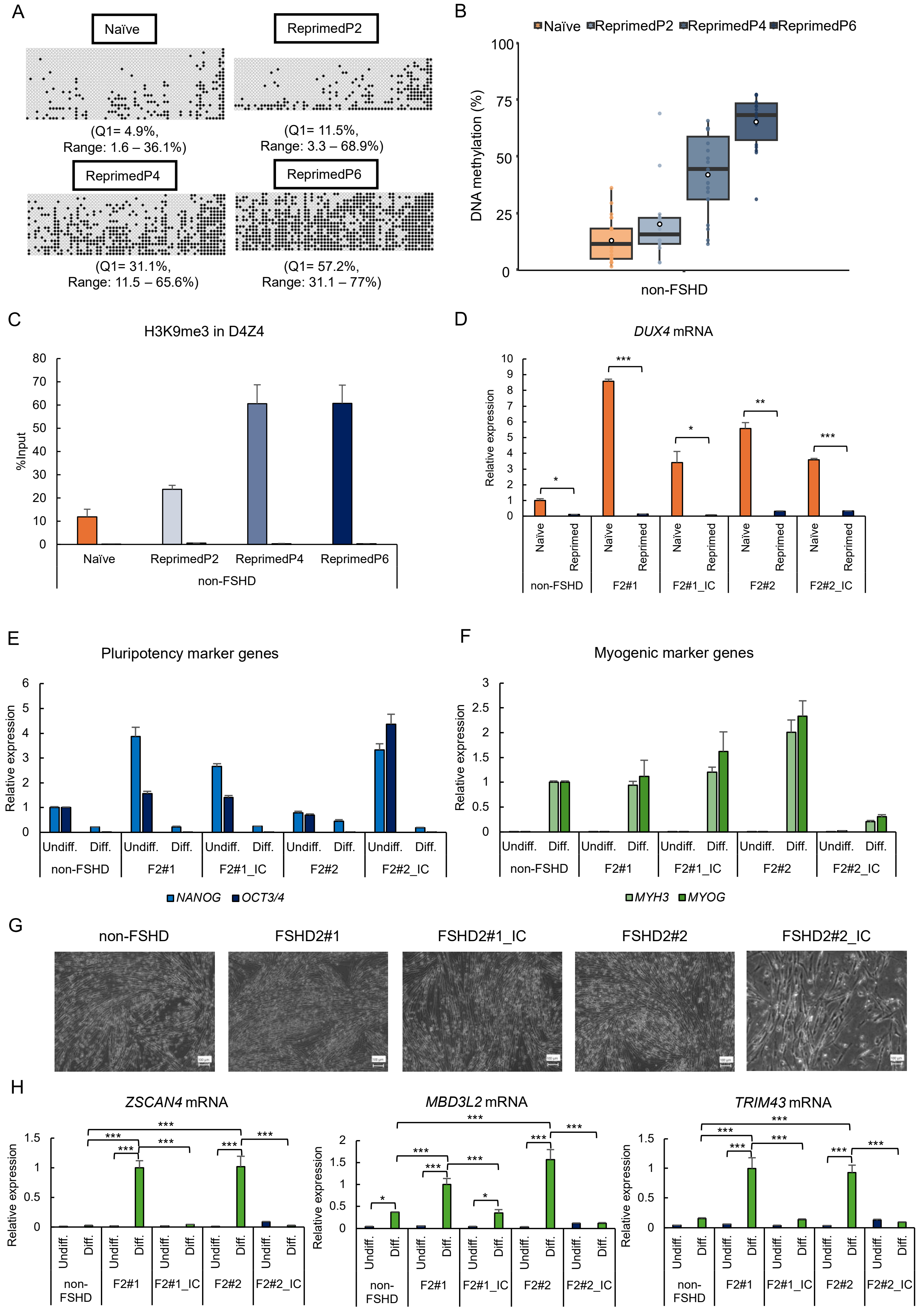

#### Supplementary Figure 2.
**Epigenetic and transcriptional dynamics during D4Z4 repression establishment and subsequent myogenic differentiation**

(A) Time-course bisulfite sequencing analysis of DNA methylation at D4Z4 during repriming of non-FSHD iPSCs. Filled and open circles indicate methylated and unmethylated CpG sites, respectively. (B) Quantification of D4Z4 DNA methylation during repriming of non-FSHD iPSCs. Each point represents an individual bacterial clone-derived bisulfite sequence. Boxes indicate the interquartile range, center lines indicate the median, and whiskers indicate the range. The Naïve and RP6 data shown in (A) and (B) are identical to the non-FSHD Naïve and Reprimed data shown in Figure 2D. (C) Time-course analysis of H3K9me3 enrichment at D4Z4 (left bar) during repriming of non-FSHD iPSCs, determined by ChIP-qPCR. Enrichment at the GAPDH promoter (right bar) is shown as a negative control. Data are expressed as percentage of input (% input). (D) Relative DUX4 mRNA expression in naïve and reprimed non-FSHD, FSHD2 #1, FSHD2 #1_IC, FSHD2 #2, and FSHD2 #2_IC iPSCs, determined by RT-qPCR. (E) Relative mRNA expression of the pluripotency marker genes *NANOG* and *OCT3/4* before and after myogenic differentiation of the indicated cell lines, determined by RT-qPCR. (F) Relative mRNA expression of the myogenic marker genes *MYH3* and *MYOG* before and after myogenic differentiation of the indicated cell lines, determined by RT-qPCR. (G) Representative phase-contrast images of myocytes differentiated from reprimed iPSCs. Scale bar, 100 μm. (H) Relative mRNA expression of the DUX4 target genes *ZSCAN4*, *MBD3L2*, and *TRIM43* before and after myogenic differentiation of the indicated cell lines, determined by RT-qPCR. Data in (C–F) and (H) are presented as mean ± SEM from three biological replicates. Statistical significance in (D) was assessed using two-tailed Student’s t tests, and statistical significance in (H) was assessed using two-way ANOVA followed by Tukey’s multiple-comparisons test. $*P < 0.05$; $**P < 0.01$; $***P < 0.001$; ns, not significant.

### Supplementary Figure 3
#### Haplotype-resolved D4Z4 DNA methylation dynamics during naïve-to-reprimed conversion in FSHD2 and IC

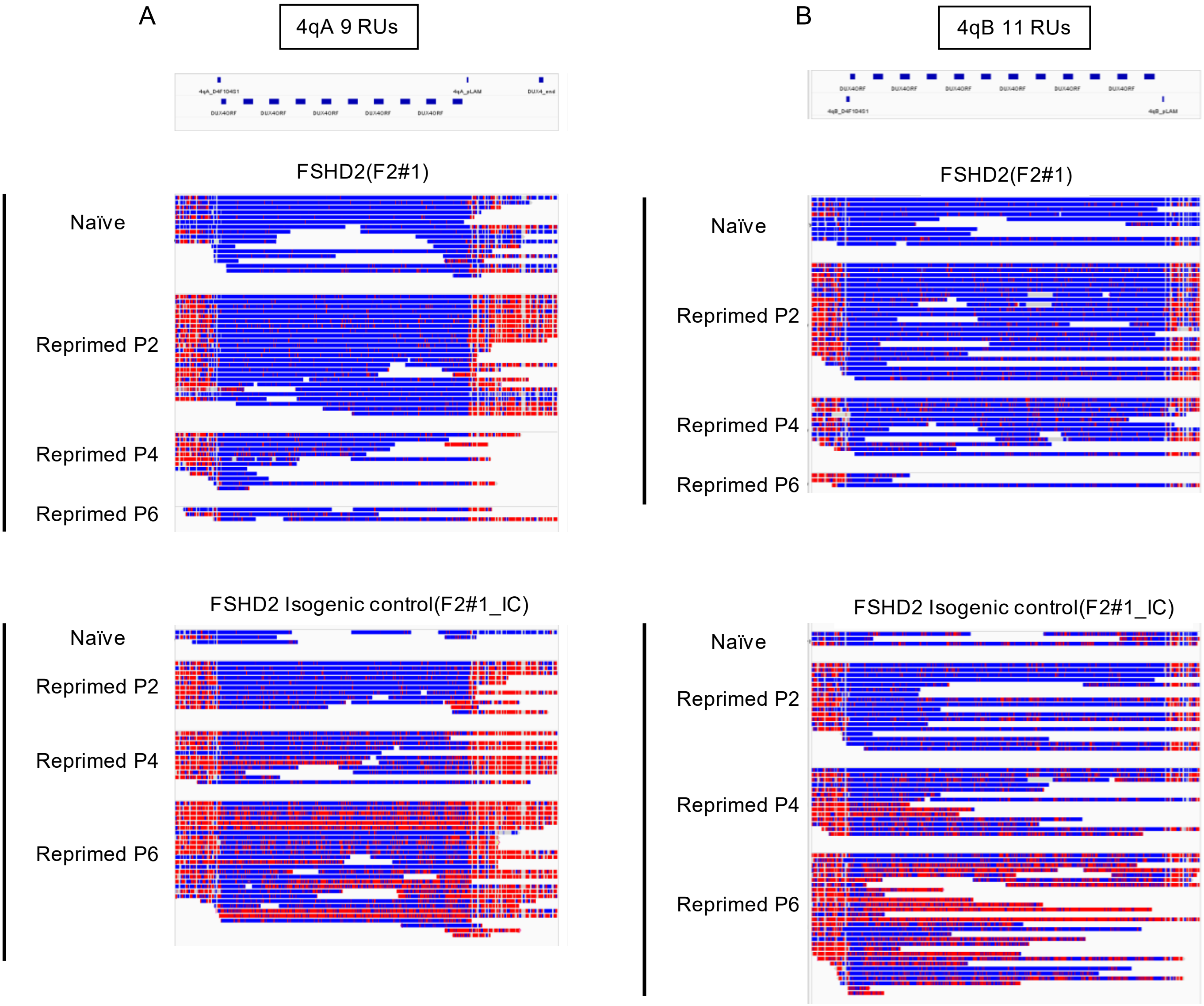


Supplementary Figure 3
Haplotype-resolved D4Z4 DNA methylation dynamics during naïve-to-reprimed conversion in FSHD2 and IC
(A, B) IGV snapshots of haplotype-resolved individual aligned reads with 5mC modifications (red: methylated; blue unmethylated) during naïve to reprimed states after two, four and six passages (P2, P4, P6) in FSHD2#1 and FSHD2#1_IC iPSCs in A) the 4qA allele with 9 ful D4Z4 RUs, B) the 4qB allele with 11 RUs.

### Supplementary Figure 4 Validation and additional analyses of D4Z4-associated proteomics during repriming

A

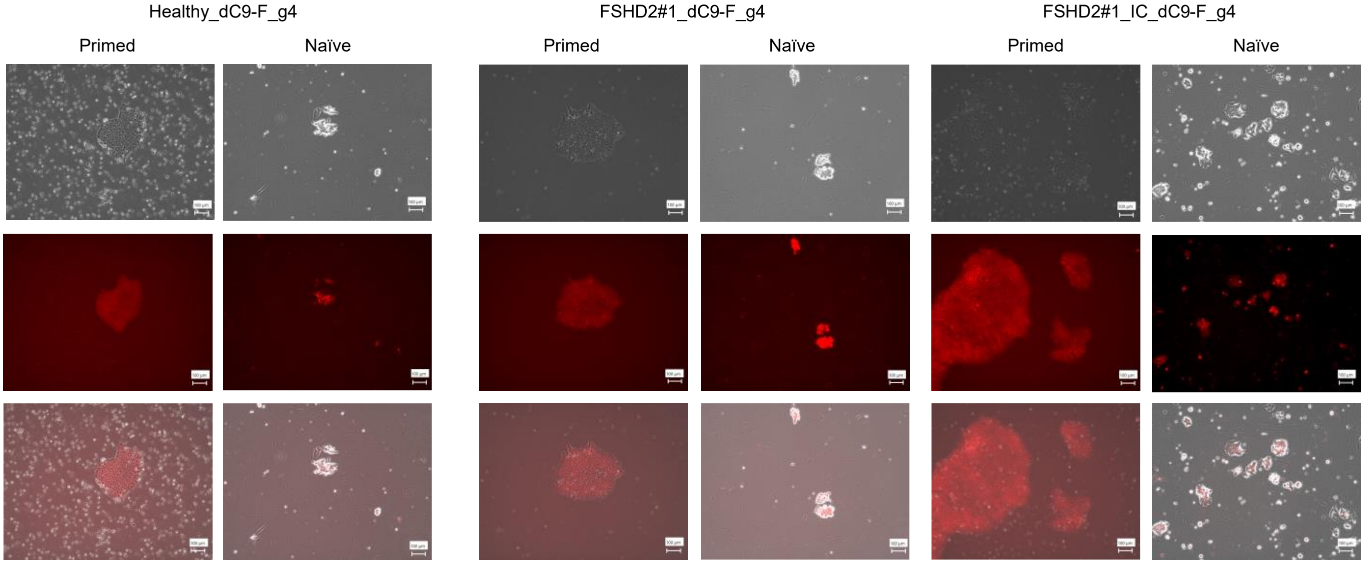


B

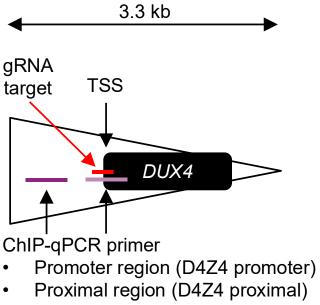


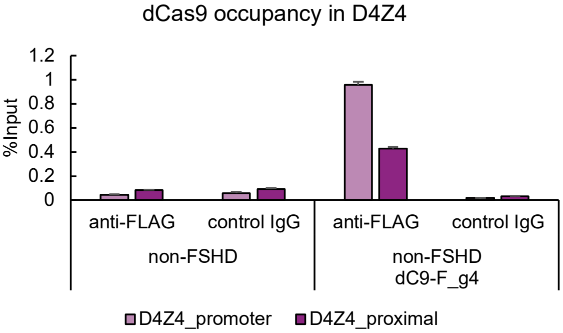


C

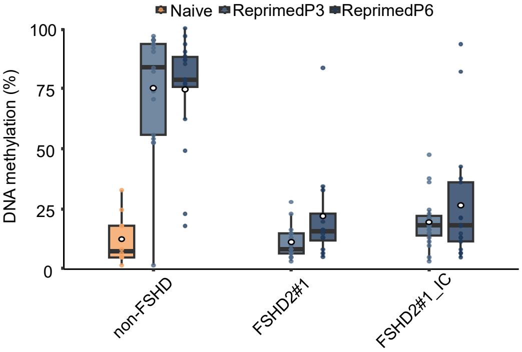


D

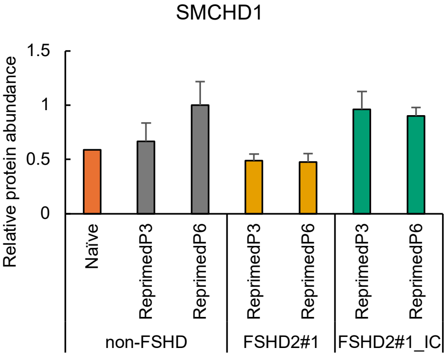

E

GO enrichment of Top 10% proteins with negative PC1 loading
(Biological Process)

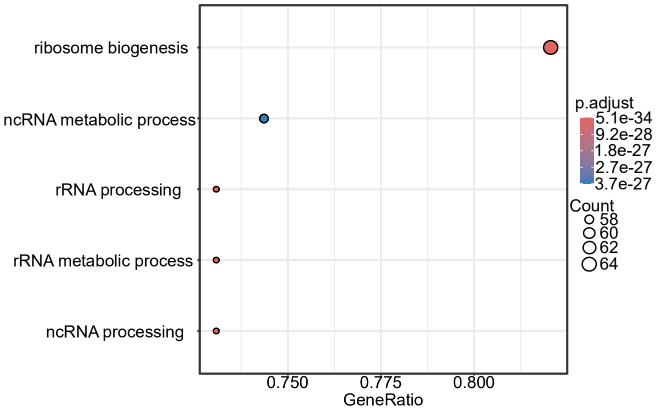


GO enrichment of Top 10% proteins with positive PC1 loading
(Biological Process)

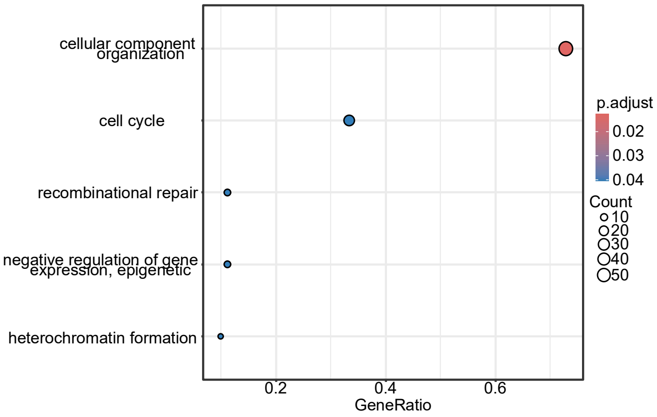


GO enrichment of Top 10% proteins with negative PC2 loading
(Biological Process)

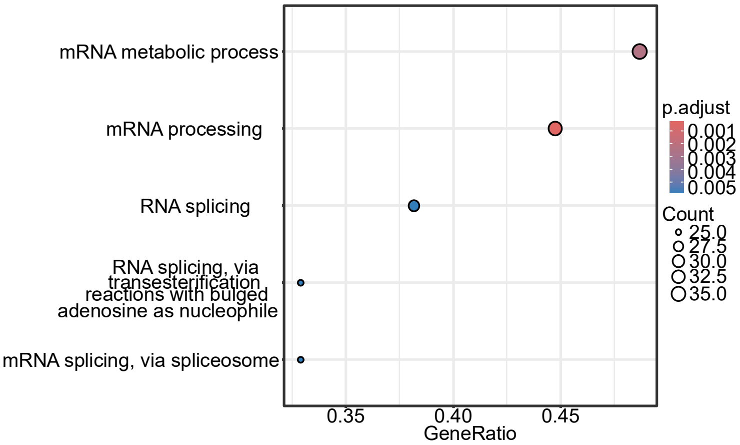


GO enrichment of Top 10% proteins with positive PC2 loading
(Biological Process)

no significant GO terms

**Supplementary Figure 4. Validation and additional analyses of D4Z4-associated proteomics during repriming**

(A) Representative phase-contrast and fluorescence microscopy images of stable non-FSHD, FSHD2 #1, and FSHD2 #1_IC iPSC lines expressing FLAG-tagged dCas9 and a D4Z4-targeting gRNA for enChIP-MS. Primed and naïve states are shown for each cell line. Expression of the gRNA construct was monitored by RFP fluorescence. Scale bar, 100 μm. (B) Validation of FLAG-dCas9 recruitment to D4Z4 by ChIP-qPCR. Left, schematic representation of a D4Z4 repeat unit showing the D4Z4-targeting gRNA site near the DUX4 transcription start site (TSS) and the positions of the promoter and proximal qPCR amplicons. Right, enrichment of FLAG-dCas9 at the indicated regions in non-FSHD cells with or without FLAG-dCas9 and D4Z4-targeting gRNA expression. ChIP was performed using an anti-FLAG antibody or control IgG, and enrichment is expressed as percentage of input (% input). Data are presented as mean ± SEM from three biological replicates. (C) Quantification of D4Z4 DNA methylation in naïve non-FSHD iPSCs and in non-FSHD, FSHD2 #1, and FSHD2 #1_IC iPSCs at reprimed passages 3 (RP3) and 6 (RP6). Boxes indicate the interquartile range, center lines indicate the median, and whiskers indicate the range. (D) Relative abundance of SMCHD1 in the D4Z4-associated proteome determined by enChIP-MS. Non-FSHD cells were analyzed in naïve, RP3, and RP6 states, whereas FSHD2 #1 and FSHD2 #1_IC cells were analyzed at RP3 and RP6. Data are presented as mean ± SEM from three biological replicates for reprimed samples; the naïve non-FSHD sample represents a single biological sample ($n = 1$). (E) Gene Ontology (GO) Biological Process enrichment analysis of proteins contributing to the top 10% of positive and negative loadings for PC1 and PC2 in the enChIP-MS principal component analysis. GO terms with adjusted $P < 0.05$ are shown. No significantly enriched Biological Process terms were identified among proteins contributing to the positive PC2 loadings. See Methods for details.

### Supplementary Figure 5 Public available NAD-seq reanalysis in hESCs

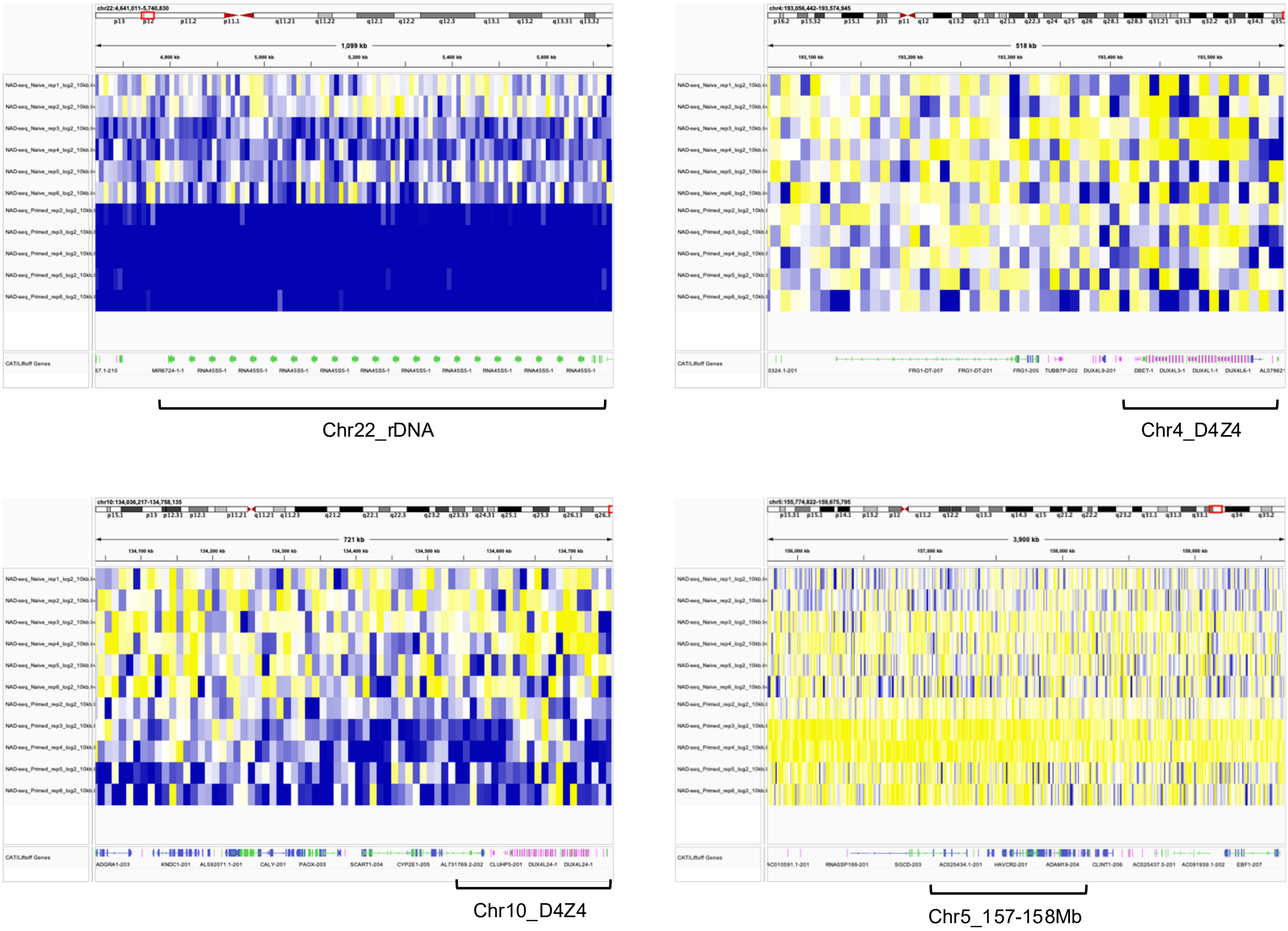


**Supplementary Figure 5. Public available NAD-seq reanalysis in hESCs**
IGV snapshots of published NAD-seq datasets from naïve and primed human embryonic stem cells (hESCs). NAD enrichment was calculated in 10-kb bins as the log2 ratio of nucleolus-associated DNA (NAD-DNA) to whole-cell DNA (WC-DNA). Bins with positive log2 ratios (NAD-DNA/WC-DNA > 0) are shown in blue, whereas those with negative log2 ratios (< 0) are shown in yellow. Representative IGV snapshots show the rDNA-containing region on chromosome 22, D4Z4-containing regions on chromosomes 4 and 10, and a low-NAD reference region on chromosome 5 (157–158 Mb) in naïve and primed hESCs.

### Supplementary Figure 6 Effects on naïve and primed pluripotency marker genes against NPM1 depletion

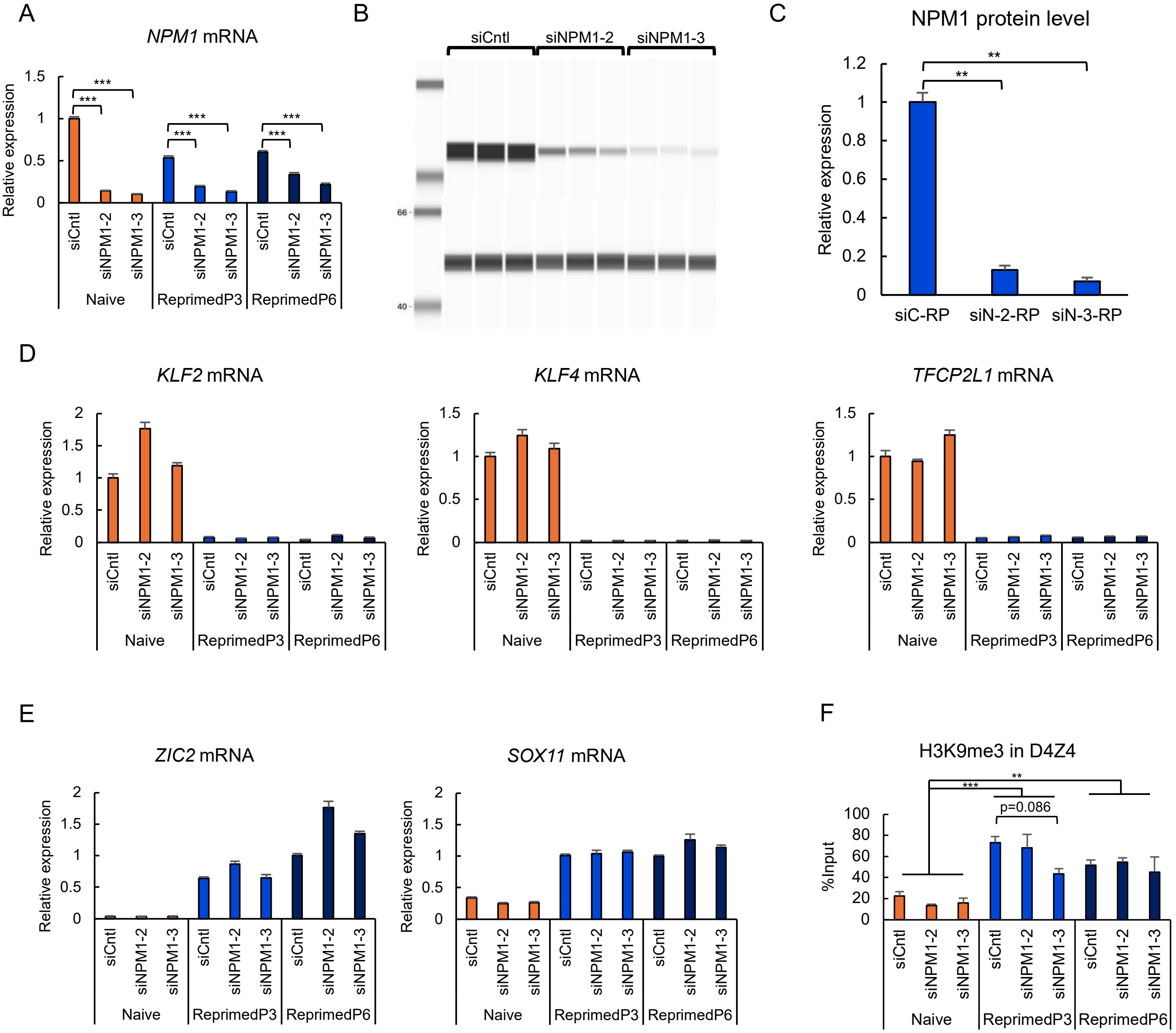



**Supplementary Figure 6. Effects on naïve and primed pluripotency marker genes against NPM1 depletion**

(A) NPM1 mRNA expression in naïve and reprimed non-FSHD iPSCs following treatment with control siRNA (siCtrl) or two independent NPM1-targeting siRNA (siNPM1), determined by RT-qPCR. (B) Representative capillary western blot (WES) analysis of NPM1 protein abundance following siCtrl or siNPM1 treatment in reprimed non-FSHD iPSCs. TBP was used as an internal loading control. (C) Quantification of NPM1 protein abundance from the Wes analysis shown in (B), normalized to TBP and expressed relative to the corresponding siCtrl condition.

(D) Relative mRNA expression of the naïve pluripotency marker genes *KLF2*, *KLF4*, and *TFCP2L1* and (E) the primed pluripotency marker genes *ZIC2* and *SOX11* in non-FSHD iPSCs during repriming following treatment with control siRNA (siCtrl) or two independent NPM1-targeting siRNAs (siNPM1-2 and siNPM1-3), determined by RT-qPCR. (F) H3K9me3 enrichment at D4Z4 in naïve, RP3, and RP6 cells following siCtrl or siNPM1 treatment, determined by ChIP-qPCR. Data are presented as mean ± SEM from four independent experiments.

### Supplementary Figure 7

Validation of FSHD1 pluripotent-state transitions and DNA methylation at the 5’DUX4 and 4qA region in the D4Z4 region

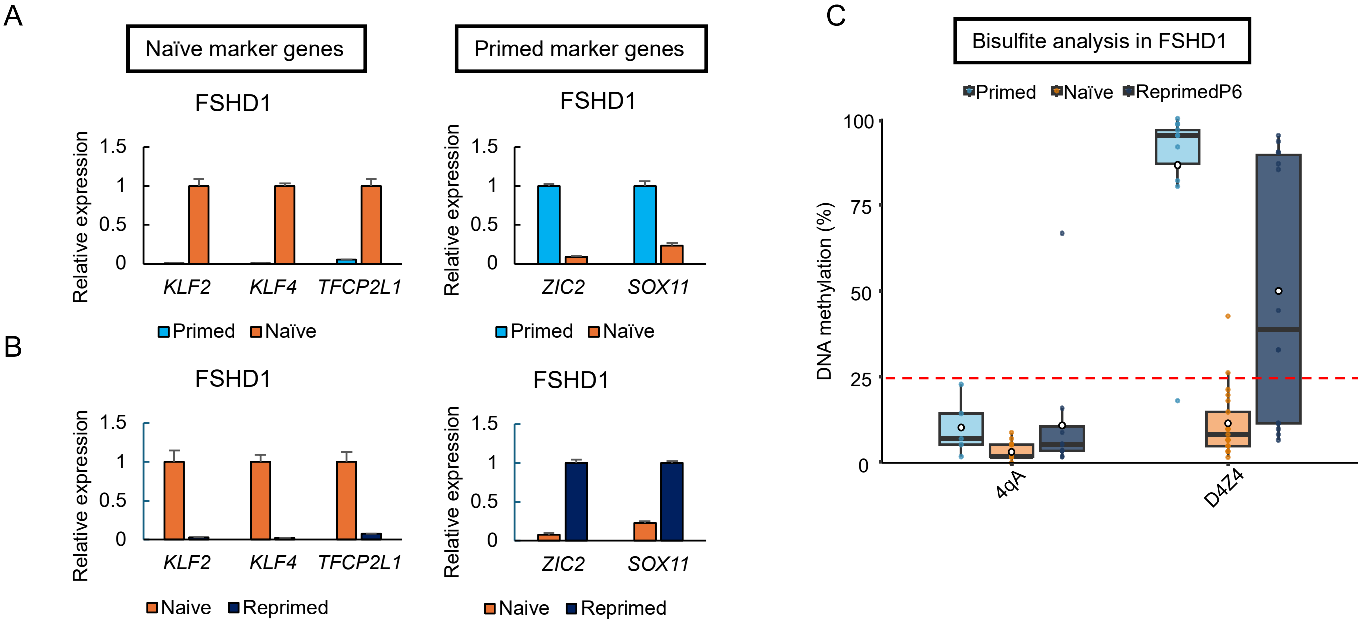



**Supplementary Figure 7. Validation of FSHD1 pluripotent-state transitions**

(A) Relative mRNA expression of the naïve pluripotency marker genes *KLF2*, *KLF4*, and *TFCP2L1* and the primed pluripotency marker genes *ZIC2* and *SOX11* in FSHD1 iPSCs during conversion from primed to naïve pluripotency, determined by RT-qPCR. (B) Relative mRNA expression of the naïve pluripotency marker genes *KLF2*, *KLF4*, and *TFCP2L1* and the primed pluripotency marker genes *ZIC2* and *SOX11* in FSHD1 iPSCs during the naïve-to-reprimed transition, determined by RT-qPCR. (C) Quantification of DNA methylation at the 4qA-specific region and D4Z4 repeat region in primed, naïve, and reprimed FSHD1 iPSCs, determined by bisulfite sequencing. Boxes indicate the interquartile range, center lines indicate the median, and whiskers indicate the range.

Supplementary Figure 8
DUX4 target gene responses to NPM1 depletion across FSHD genetic backgrounds

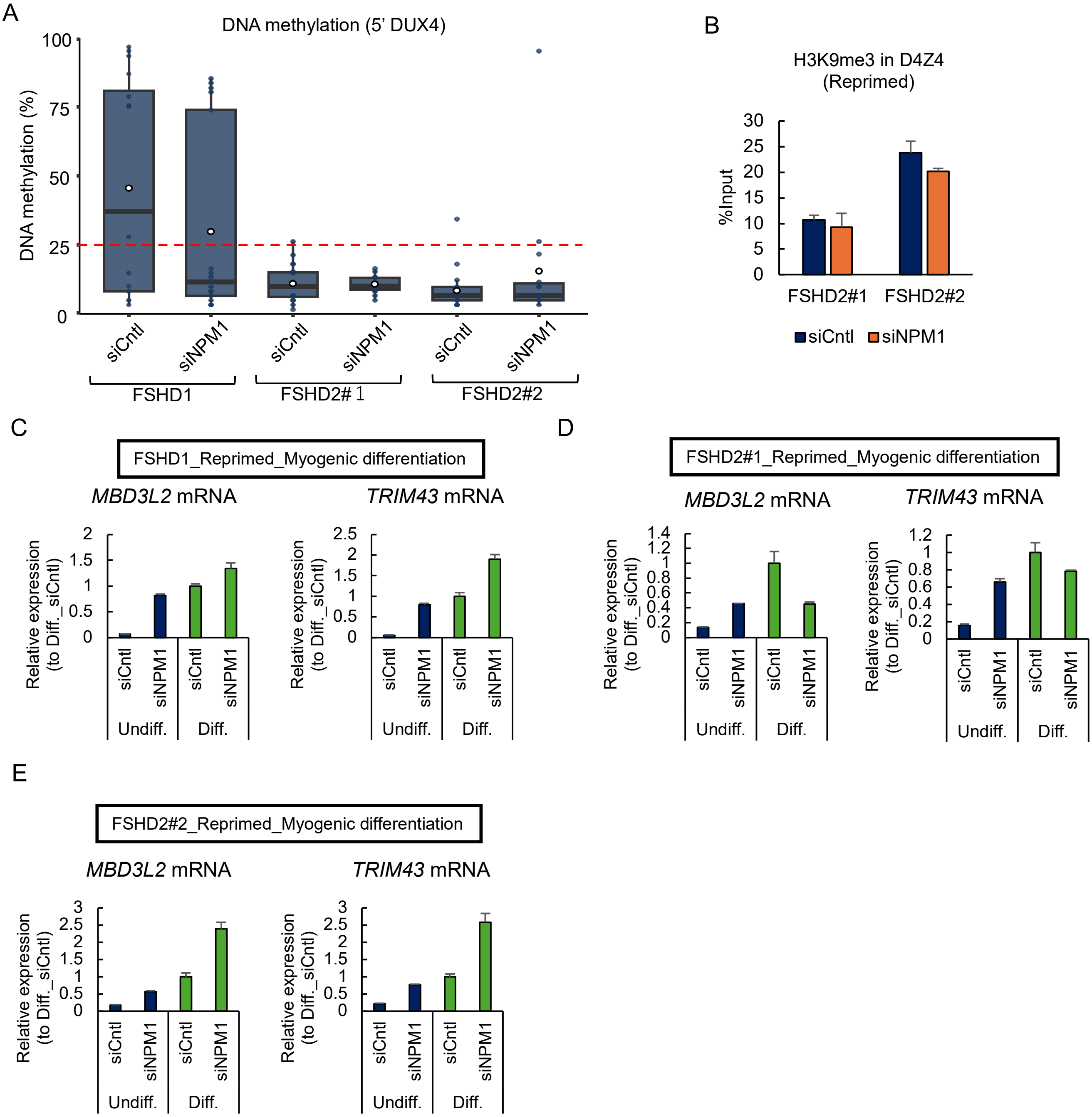


**Supplementary Figure 8. DUX4 target gene responses to NPM1 depletion across FSHD genetic backgrounds**
(A) Quantification of DNA methylation at the D4Z4 repeat region in FSHD1, FSHD2#1, FSHD2#2 iPSCs following siCtrl or siNPM1 treatment, determined by bisulfite sequencing. (B) H3K9me3 enrichment at D4Z4 in FSHD2#1, FSHD2#2 iPSCs following siCtrl or siNPM1 treatment, determined by ChIP-qPCR (C-E) Relative mRNA expression of the DUX4 target genes *MBD3L2* and *TRIM43* before and after myogenic differentiation of FSHD1 (D), FSHD2 #1 (E), and FSHD2 #2 (F) cells treated with siCtrl or siNPM1 during repriming, determined by RT-qPCR. Data are presented as mean ± SEM from three biological replicates. Statistical significance was assessed using two-way ANOVA followed by Tukey’s multiple-comparisons test. $P < 0.05$; $P < 0.01$; $P < 0.001$; ns, not significant.

### Supplementary Figure 9.

Validation and additional analyses of SMCHD1-knockout iPSCs and DNA methylation dynamics at D4Z4 and other macrosatellite array

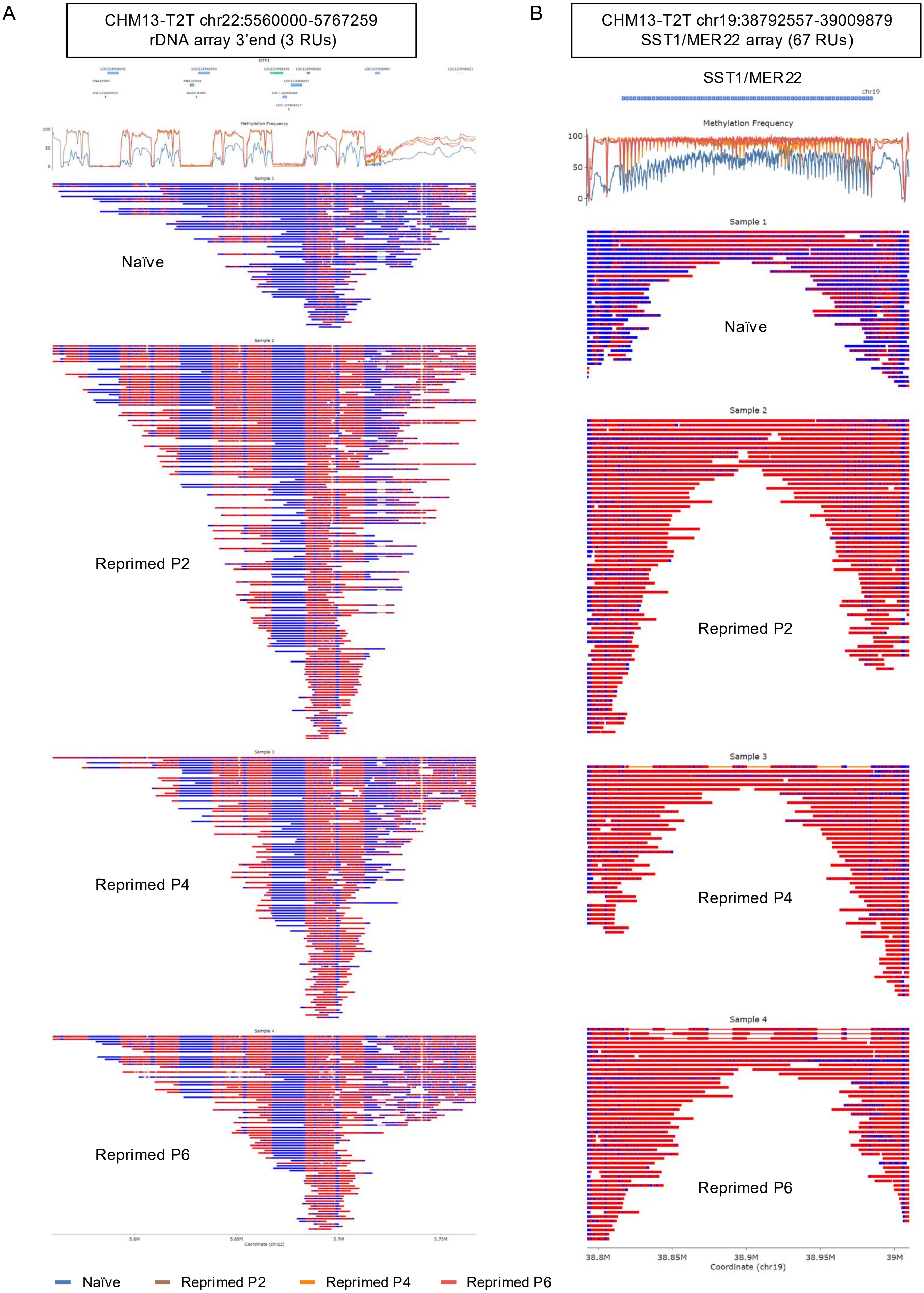

Supplementary Figure 9.
Validation and additional analyses of SMCHD1-knockout iPSCs and DNA methylation dynamics at D4Z4 and other macrosatellite array

C

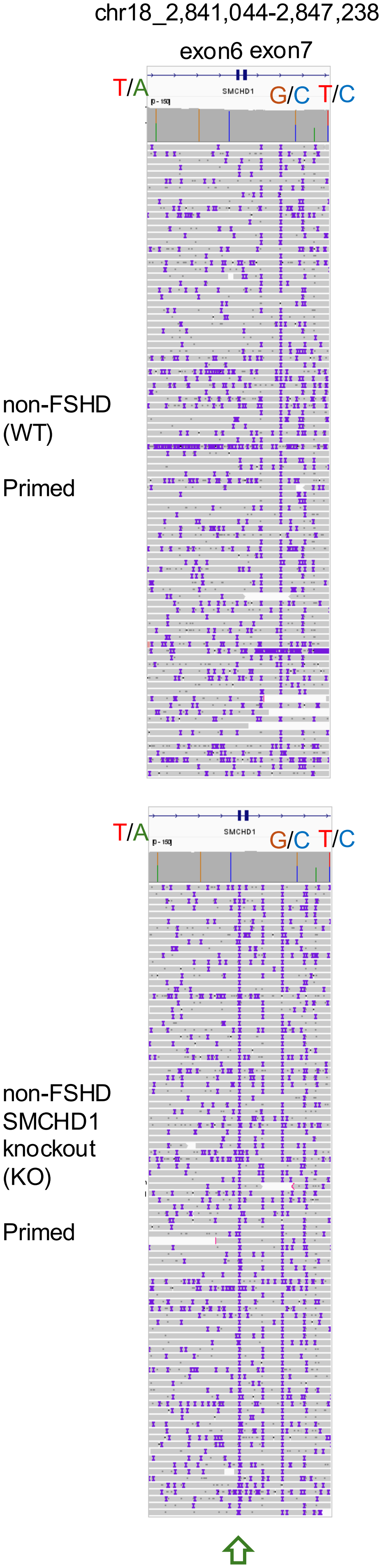


D

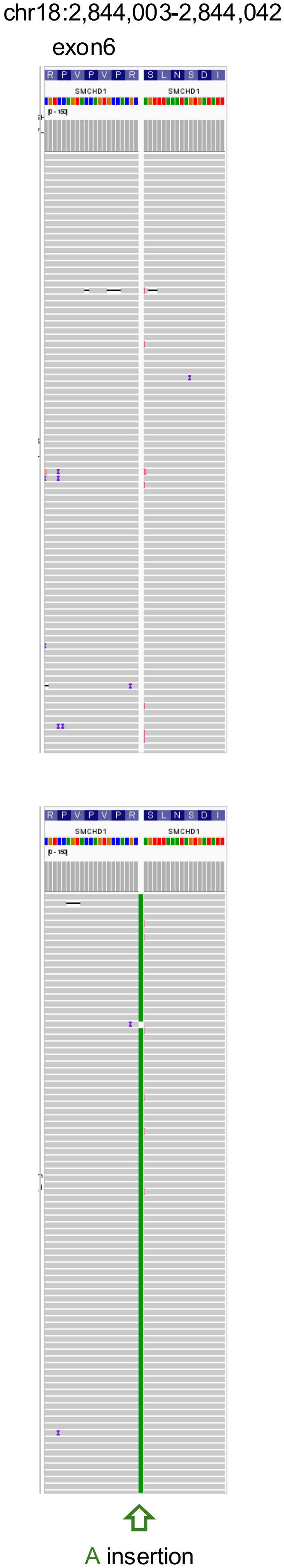


E

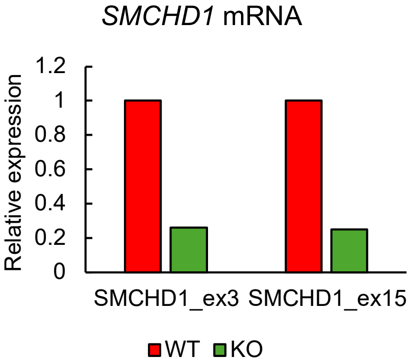


F

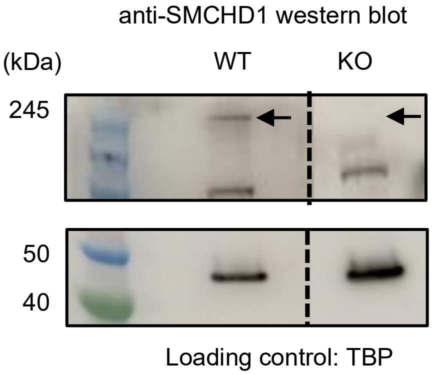


G

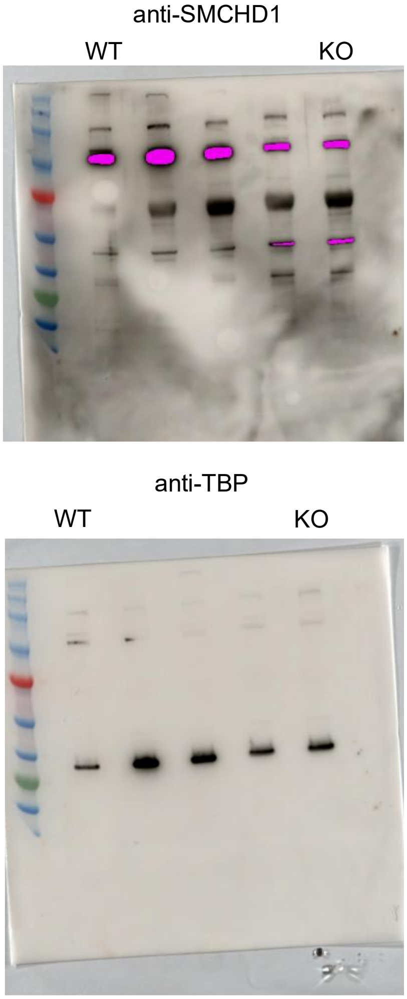

### Supplementary Figure 9.

Validation and additional analyses of SMCHD1-knockout iPSCs and DNA methylation dynamics at D4Z4 and other macrosatellite array

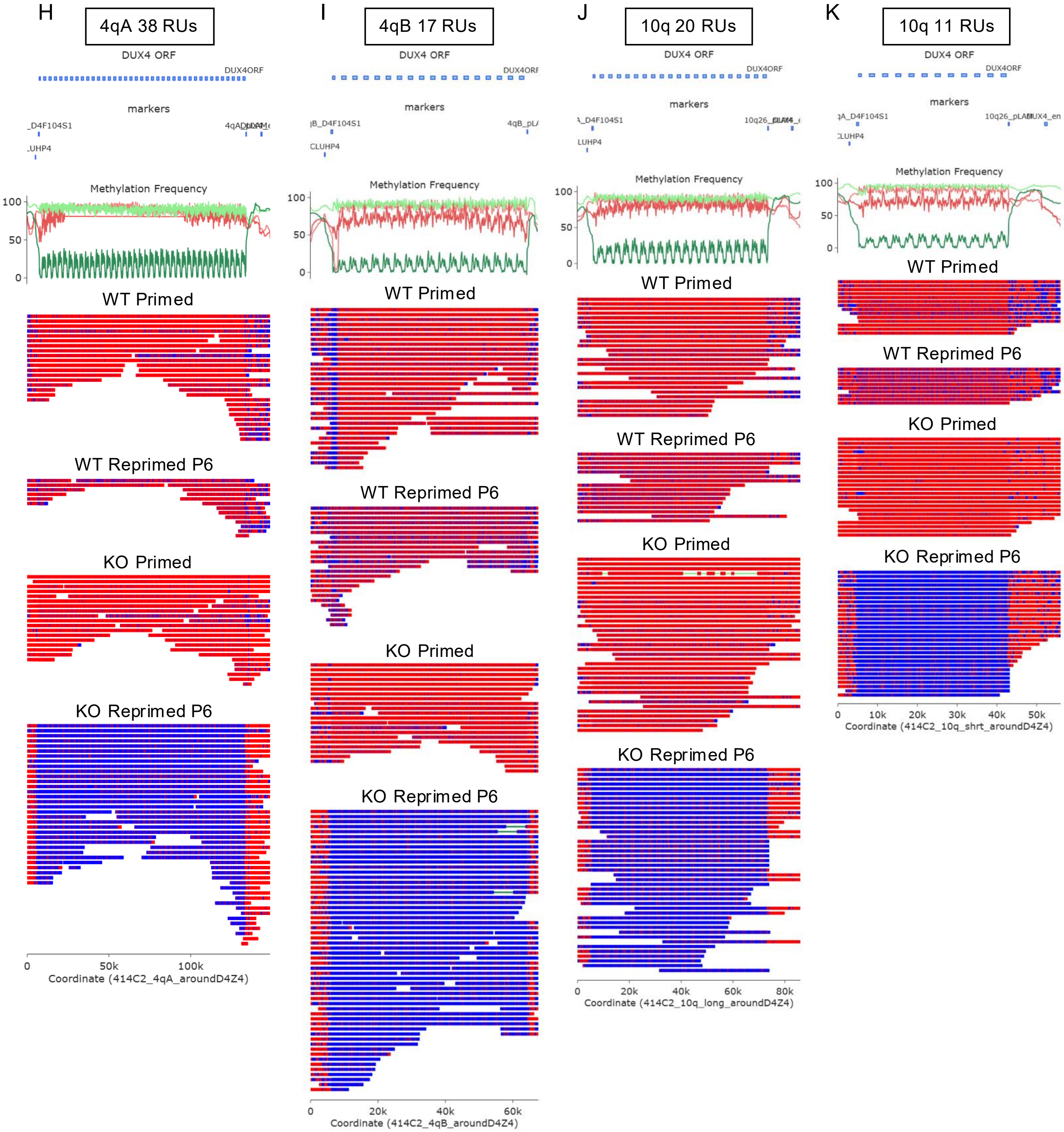

### Supplementary Figure 9.

Validation and additional analyses of SMCHD1-knockout iPSCs and DNA methylation dynamics at D4Z4 and other macrosatellite array

**L**

CHM13-T2T chr22:5560000-5767259
rDNA array 3’end (3 RUs)

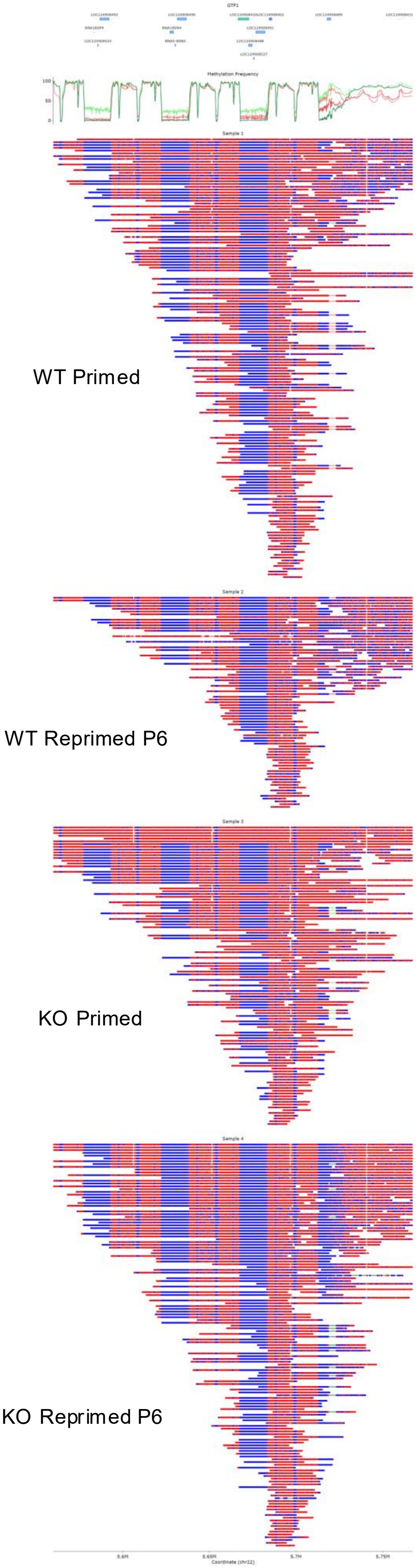


**M**

CHM13-T2T chr19:38792557-39009879
SST1/MER22 array (67 RUs)

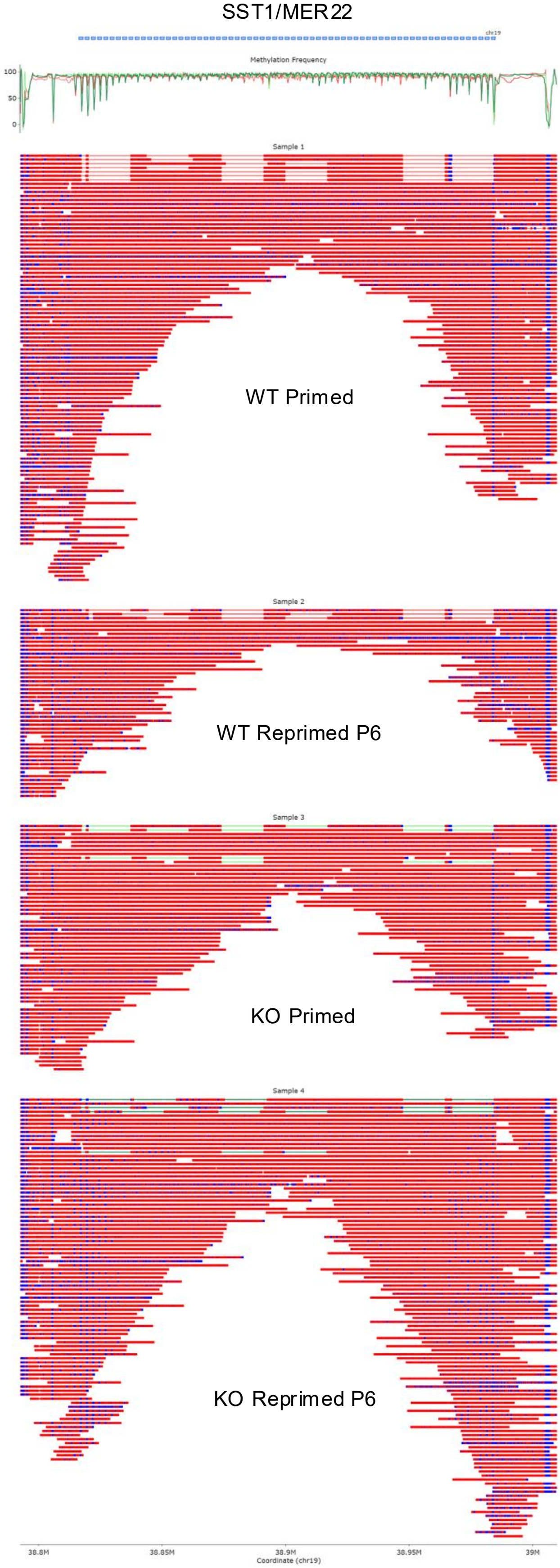

### Supplementary Figure 9.

#### Validation and additional analyses of SMCHD1-knockout iPSCs and DNA methylation dynamics at D4Z4 and other macrosatellite arrays

(A, B) Methylation frequency plots and haplotype-resolved individual aligned reads with 5mC modifications (red: methylated; blue unmethylated) during naïve-to-reprimed conversion of non-FSHD iPSCs at (A) the 3′ end of the chromosome 22 rDNA array (CHM13-T2T, chr22:5,560,000–5,767,259) and (B) the chromosome 19 SST1/MER22 array (CHM13-T2T, chr19:38,792,557–39,009,879). DNA methylation profiles are shown for naïve cells and reprimed cells at passages 2, 4, and 6 (RP2, RP4, and RP6). (C–G) Validation of SMCHD1-knockout (KO) non-FSHD iPSCs. (C-D) IGV snapshots of long-read sequencing reads of the CRISPR/Cas9-edited SMCHD1 locus. (C) The genomic region spanning exons 6 and 7 in the CHM13-T2T refference genome is shown, together with the sequence alterations identified in the edited allele. Note that equal detection of allele-specific SNPs in WT and KO confirmed the A insertion occurred in both alleles in KO. (D) Magnified snapshots around the introduced mutation in (C). Note that A insertion is commonly detected in the aligned reads. (E) Relative SMCHD1 mRNA expression in WT and SMCHD1-KO iPSCs, determined by RT-qPCR using primer sets targeting exons 3 and 15. (F) Western blot analysis of SMCHD1 protein abundance in wild-type (WT) and SMCHD1-KO iPSCs. TBP was used as a loading control. (G) The whole unprocessed image of Western blot analysis in (F). (H–K) Haplotype-resolved methylation frequency plots and individual aligned reads with 5mC modifications in primed and RP6 WT and SMCHD1-KO iPSCs at (H) the 4qA allele containing 38 full D4Z4 repeat units (RUs), (I) the 4qB allele containing 17 RUs, (J) the longer 10q allele containing 20 RUs, and (K) the shorter 10q allele containing 11 RUs. (L, M) Methylation frequency plots and individual aligned reads with 5mC modifications in primed and RP6 WT and SMCHD1-KO iPSCs at (L) the 3′ end of the chromosome 22 rDNA array (CHM13-T2T, chr22:5,560,000–5,767,259) and (M) the chromosome 19 SST1/MER22 array (CHM13-T2T, chr19:38,792,557–39,009,879).
